# A systematic meta-analysis of transposable element transcriptional signatures predicts aging in *Caenorhabditis elegans*

**DOI:** 10.64898/2026.12.01.770511

**Authors:** Juan I. Bravo, Sean P. Curran

**Affiliations:** Leonard Davis School of Gerontology, University of Southern California, Los Angeles, CA 90089, USA

**Keywords:** Aging, Transposons, Transcriptomics, Regulators, Biomarker, Clock

## Abstract

Age-associated failure of genome regulation is widely proposed to derepress transposable elements (TEs), but whether TE transcripts rise uniformly across loci and tissues and whether they contain information about biological age remains unresolved. Here, we systematically reanalyzed publicly available *Caenorhabditis elegans* bulk and single-nucleus transcriptomes to define TE transcriptional dynamics across adult aging. Rather than a global unidirectional increase, we identified reproducible, bidirectional remodeling of TE transcripts that was strongly dependent on TE identity and tissue context. Cross-study meta-analysis yielded TE-WormAge, a robust locus-level signature that tracked chronological aging in independent cohorts. Integrated gene-TE co-expression networks connected aging-associated TE programs to translation and proteostasis, RNA surveillance, and neuronal functions, while perturbation of the phenylalanine tRNA synthetase *fars-1* or the nonsense-mediated decay factor *smg-2* partially recapitulated age-associated TE signatures. Single-nucleus analyses further resolved cell-specific and tissue-specific TE trajectories that are obscured in whole-animal measurements. Finally, a 24-locus TE transcriptomic clock predicted age with high accuracy in training data and generalized to independent cohorts, including detection of a reduced aging rate in long-lived *daf-2* mutant animals. These findings reposition the repetitive genome from a uniformly derepressed consequence of aging to a structured, tissue-resolved molecular readout linked to conserved pathways of aging and establish TE transcripts as an underused source of biomarkers and candidate regulatory mechanisms.

## INTRODUCTION

Transposable elements (TEs) are abundant, evolutionarily dynamic components of eukaryotic genomes whose transcription and mobilization can reshape gene regulation, genome structure, and cellular identity. Because new insertions can disrupt coding or regulatory sequences, organisms deploy layered chromatin accessibility and RNA-based defenses to constrain TE activity. These defenses can erode with age, and age-associated TE activation has been linked to heterochromatin loss, genome instability, and sterile inflammation in several systems [1–4]. Interventions that preserve heterochromatin or suppress retrotransposition can delay age-associated phenotypes in flies and mammals, while direct reduction of active TE families can extend lifespan in *Caenorhabditis elegans* (*C. elegans*) [2, 3, 5]. These observations support a causal role for at least some TEs in aging, but they do not establish that the TE transcriptome behaves as a single, uniformly increasing entity.

*C. elegans* provides a powerful system in which to resolve this question across an intact animal. In the germline, Piwi-interacting RNAs and WAGO-class small interfering RNAs survey transcripts and enforce transgenerational silencing of foreign and repetitive sequences [6–8]. Somatic TE control is less completely defined, although ERI-6/7/MOV10 and Adenosine Deaminase RNA Specific (ADAR)-dependent pathways suppress endogenous viral elements and LTR retrotransposons, and the HNRNPC ortholog HRPC-1 restrains somatic Tc1 mobilization [1, 9]. Age-dependent changes in repressive H3K9 methylation are also accompanied by selective, not global, activation of repetitive elements in aged populations [10]. Together, these findings suggest that TE regulation in *C. elegans* is distributed across distinct molecular pathways and cellular compartments and may therefore generate element-specific and tissue-specific aging trajectories.

A major obstacle to defining those trajectories is that TE-derived reads are difficult to assign. Repetitive sequence similarity creates multi-mapping ambiguity; subfamily-level estimates gain sensitivity by pooling related copies but obscure locus-specific regulation, whereas locus-level estimates provide genomic resolution at the cost of power for young, highly similar elements [11, 12]. Moreover, reads overlapping intronic or exonic TEs can arise from autonomous TE transcription, host-gene transcription, intron retention, or exonization, and reads overlapping intergenic TEs can arise from autonomous TE transcription, transcriptional readthrough, or transcription by nearby gene promoters. Intron retention and readthrough both increase in aging and can inflate apparent TE expression if genomic context is ignored [10, 13]. These issues are especially important in whole animals, where shifts in tissue composition and cell state can be mistaken for cell-intrinsic regulation. A rigorous view of TE aging therefore requires complementary quantification levels, replication across cohorts, and tissue-resolved analysis.

The same complexity that complicates TE measurement may also make TE transcripts informative biomarkers. Transcriptomic clocks can capture organismal age and reveal altered aging rates in long-lived *C. elegans* genotypes and interventions [14]. Yet, most clocks and curated aging signatures exclude repetitive sequences, leaving a substantial fraction of the transcribed genome untested. If age remodels reproducible combinations of TE loci rather than simply increasing total TE abundance, those combinations could encode chronological age, biological aging rate, and the activity of pathways that govern genome maintenance, proteostasis, metabolism, and stress responses. Though whole-animal TE expression dynamics across aging *C. elegans* were previously characterized through pairwise age-group comparisons from a single dataset [19], a rigorous, systematic analysis of bulk, aging-associated TE transcriptional profiles, and their age-predictive potential, remains to be conducted. Moreover, though TE expression dynamics across early *C. elegans* embryo development were characterized at the single-cell level [15], little is known about TE transcriptomic trajectories across adult aging somatic and germline cells.

Here, we integrate bulk and single-nucleus RNA-sequencing datasets to construct a systematic, locus- and subfamily-resolved atlas of TE transcription during *C. elegans* aging. We identify TE changes that replicate across independent cohorts, derive a cross-study TE-WormAge signature, and use a gene-TE co-expression network and targeted perturbation datasets to nominate proteostasis and RNA-surveillance pathways as candidate regulators of the aging TE landscape. We then resolve these signatures across individual cells and tissues and develop a TE-based transcriptomic clock that predicts chronological age and detects a reduced aging rate in long-lived *daf-2* mutant animals [16–18]. Collectively, this work establishes that aging reorganizes the TE transcriptome in a reproducible but heterogeneous manner and reveals the repetitive genome as both a mechanistic interface and an untapped source of aging biomarkers.

## RESULTS

### The TE transcriptional landscape is heterogeneously remodeled in aging whole animals

A reanalysis of transcriptomic aging datasets from diverse model systems previously reported heighted TE transcription in aging *C. elegans,* based on pairwise comparisons of the organism-level transcriptomes at varied ages [19]. However, it remains unclear whether some TEs change linearly with age and whether the TE transcriptional landscape is reproducibly remodeled during aging. To address these questions, we reanalyzed publicly available transcriptomic data of aging that examined whole organism-derived RNAs using the TEtranscripts and TElocal tools [11], which were specifically designed for the quantification of TE transcripts at the subfamily and locus level, respectively (**Figure 1A**). Conducting quantifications at both levels affords complementary advantages: locus-level quantification is specific to individual TE copies but is often less accurate for evolutionarily younger TEs with many exact or highly similar copies, and subfamily-level quantification achieves greater accuracy by aggregating counts from TE copies belonging to the same subfamily but, in doing so, sacrifices specificity [12]. Though we largely focus on the TE transcriptional landscape, both of these tools also quantify traditional gene expression in parallel, allowing for a simultaneous characterization of gene and TE transcriptional changes with age.

**Figure 1.**
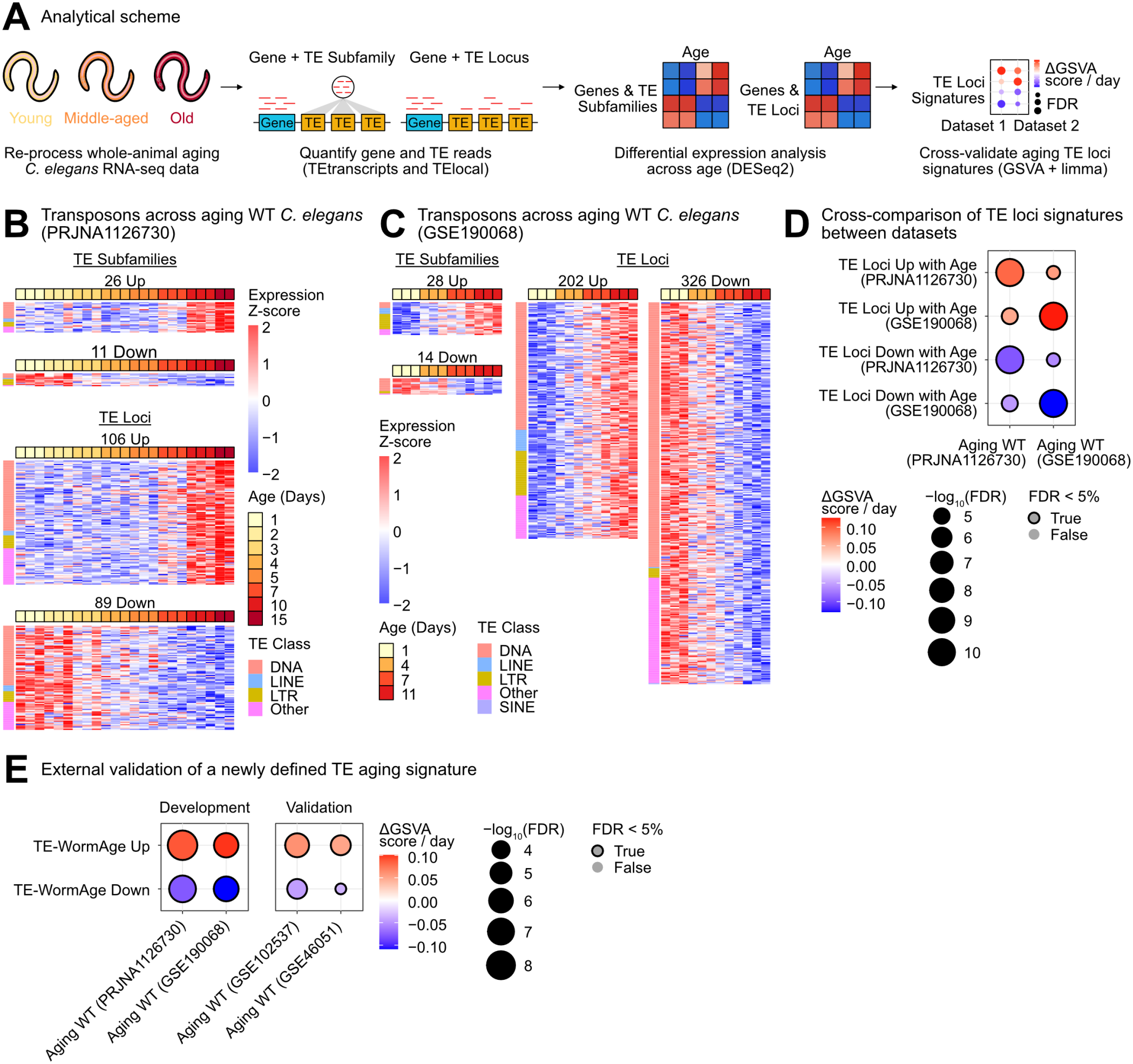
The TE transcriptional landscape is bi-directionally remodeled in aging *C. elegans*. **(A)** An analytical scheme for quantifying differences in TE transcriptional levels across age and across datasets for whole animals. **(B)** Heatmaps for significant (FDR < 5%) differentially expressed TE subfamilies and TE loci across aging whole animals from study PRJNA1126730. The relative transcript levels are represented as row-wise expression z-scores. N = 2-3 biological replicates per age group. **(C)** Heatmaps for significant (FDR < 5%) differentially expressed TE subfamilies and TE loci across aging whole animals from a second, independent study, GSE190068. N = 3 biological replicates per age group. **(D)** A dot plot cross-comparing age-associated changes in enrichment of the TE loci signatures identified in **(B)** and **(C)**. The dot color represents the average change in a TE signature’s GSVA enrichment score per day as estimated by limma, with positive values indicating increasing enrichment with age and negative values indicating decreasing enrichment with age. The dot size represents the -log_10_(FDR) with larger dots indicating stronger statistical significance. Black outlines around dots indicate significant (FDR < 5%) associations between TE signatures’ GSVA enrichment scores and age. **(E)** A dot plot depicting age-associated changes in enrichment of a newly developed TE locus-based aging signature, TE-WormAge. This signature was developed by meta-analyzing the aging-associated transcriptomic changes in **(B)** and **(C)** and then validated in two independent aging WT animal datasets (GSE102537 and GSE46051). The dot color represents the change in the TE-WormAge signature’s GSVA enrichment score per day, the dot size reflects the statistical significance, and black outlines around dots indicate significant (FDR < 5%) associations between TE-WormAge GSVA enrichment scores and age. FDR: False Discovery Rate, GSVA: Gene Set Variation Analysis, LINE: Long INterspersed Element, LTR: Long Terminal Repeat, SINE: Short INterspersed Element, TE: Transposable Element, WT: Wild-type.

We first applied these tools to a publicly available dataset encompassing wild-type (WT) whole animals at days 1, 2, 3, 4, 5, 7, 10, and 15 of adulthood (PRJNA1126730) [20]. Multidimensional scaling (MDS) of gene expression profiles demonstrated that samples clustered by age (Figure S1A; left panel). Additionally, although samples from early adulthood exhibited greater dispersion in the MDS plot, the TE locus expression profiles also shifted along the aging axis (Figure S1A; right panel). We then carried out differential expression analysis with respect to age using a linear model to identify TEs that progressively change with age (**Figure 1B**; Table S1A-B). At the subfamily level, 26 TEs were significantly (FDR < 5%) upregulated and 11 TEs were significantly downregulated with age. At the locus level, 106 TEs were significantly upregulated and 89 TEs were significantly downregulated with age. Consistent with the dominance of DNA transposons in the *C. elegans* genome [21, 22], DNA transposons were the most abundant TE class among both age-upregulated and age-downregulated loci, with smaller numbers of Long INterspersed Element (LINE) and long terminal repeat (LTR) loci represented in each group. The majority of differentially expressed TE loci were intronic or overlapped an annotated gene exon (Figure S1C; Table S1C), though ∼30-40% of differentially expressed TE loci originated from intergenic copies. These results reflect the TE transcriptional landscape in chronologically aged *C. elegans*.

To assess whether observed changes in the TE transcriptional landscape in aging *C. elegans* were a general biological feature and not a dataset-specific artefact, we reanalyzed a second publicly available dataset encompassing WT whole animals at days 1, 4, 7, and 11 of adulthood (GSE190068) [17] (**Figure 1C**). MDS analysis revealed a clear segregation of samples by age with both the gene and TE locus expression profiles (Figure S1B), as they did with the previous dataset. Again, we detected bi-directional alterations in TE transcription with age (Table S1D-E). At the subfamily level, 28 TEs were significantly upregulated and 14 TEs were significantly downregulated with age. At the locus level, 202 TEs were significantly upregulated and 326 TEs were significantly downregulated with age. Similar to the first dataset, most aging-associated TE loci were DNA transposons, with a smaller number belonging to the LINE, LTR, and Short INterspersed Element (SINE) TE classes. Compared to the first dataset, more intergenic TE loci were upregulated with age (∼48.5%) and more intronic TE loci were downregulated with age (∼72.7%) (Figure S1C). Thus, we observe parallels in the TE transcriptomes of two independently maintained populations of animals.

Finally, to systematically compare age-responsive TE loci across datasets, we used Gene Set Variation Analysis (GSVA) [23] and limma [24] to perform a cross-validation assessing whether age-remodeled TE loci in one dataset behaved similarly in the other dataset (**Figure 1D**; Figure S1D; Table S1F-G). For a set of biologically related genes (such as genes in a pathway or genes responding to an intervention), GSVA calculates a per-sample enrichment score that represents the relative activity level of that pathway or gene signature. Consequently, for any collection of gene sets, GSVA transforms a gene expression matrix into a gene set enrichment score matrix. Gene sets with enrichment scores that differ significantly in response to a treatment of interest can then be identified using differential analysis packages such as limma [24]. Applying this analytical paradigm, we observed that gene sets comprising TEs upregulated or downregulated with age in one dataset exhibited significantly increasing or decreasing GSVA enrichment scores with age, respectively, in the other dataset. We do note, however, that association effect sizes were smaller and statistical evidence was weaker for TE sets in the external dataset analyses compared to same-dataset analyses, possibly reflecting differences between datasets. Nonetheless, these results suggest that there are TE locus transcripts that are commonly and bi-directionally remodeled in aging *C. elegans*. This cross-cohort concordance establishes bidirectional TE remodeling, not global derepression, as a reproducible molecular feature of molecular aging.

### Development of TE-WormAge, a TE gene set that tracks aging

Several gene sets demarcating features of aging have previously been developed, such as SenMayo [25], a set of biomarkers for identifying senescent cells, CellAge [26], a set of regulatory genes driving cellular senescence, and GenAge [27], a set of genes related to aging or longevity across model organisms. Gene sets such as these have practical utility, allowing researchers to preliminarily assess the potential impact of longevity interventions on aging or aging-associated features by first characterizing how these molecular signatures respond to those interventions. Currently, transposons and other repetitive elements largely remain omitted from aging-associated molecular signature databases, making these databases incomplete descriptors of the features they aim to track.

To begin to address this gap, we define TE-WormAge, a set of transposable element loci associated with chronological age in *C. elegans*. To remove potential noise from dataset-specific idiosyncrasies and define TE loci that robustly change with age, we meta-analyzed the locus-level differential expression results from PRJNA1126730 and GSE190068 (**Figure 1B-C**) using Fisher’s method and identified TEs with concordant and significant (combined FDR < 5%) aging-associated changes (Table S1H). Thus, we generated a gene set collection of 98 upregulated and 103 downregulated TE loci with age. The genomic features surrounding these loci were similar among upregulated and downregulated TEs, with ∼47-56% derived from intronic copies, ∼10-13% derived from exon-overlapping copies, and 32-40% derived from intergenic copies (Figure S2A). Applying the GSVA and limma approach, we observed that gene sets comprising TE-WormAge loci upregulated or downregulated with age exhibited significantly increasing or decreasing GSVA enrichment scores with age, respectively, in each of the two development datasets (**Figure 1E**; Figure S2D; Table S1I-J). Moreover, association effect sizes and statistical support were less variable compared to what was observed using single-study signatures (**Figure 1D**). TE-WormAge may thus be useful as a molecular signature of *C. elegans* chronological aging.

To test this hypothesis, we reanalyzed two more aging *C. elegans* datasets that we used as validation cohorts for our TE-WormAge molecular signature. These datasets included one cohort of animals at days 1, 7, 14, and 21 of adulthood (GSE102537) [16] and one cohort of animals at days 1, 5, 10, and 20 of adulthood (GSE46051) [18]. Similar to the two prior datasets, samples exhibited a clear separation by age using either gene or TE locus expression profiles (Figure S2B-C). Applying the GSVA and limma paradigm, we observed that gene sets comprising TE-WormAge loci upregulated or downregulated with age exhibited significantly increasing or decreasing GSVA enrichment scores with age, respectively, in each of the two validation datasets (**Figure 1E**; Figure S2D; Table S1K-L). These results demonstrate that TE-WormAge can track chronological aging and may be useful in future work assessing whether longevity interventions decelerate or accelerate aspects of aging. Thus, TE-WormAge generalizes across discovery and validation cohorts and provides a portable signature for testing how genetic, dietary, or pharmacological interventions reshape aging trajectories.

### Co-expression analysis identifies aging-associated TE modules enriched for proteostasis and neuronal signatures

Two central questions in the fields of transposon and aging biology are: what aging-associated genetic programs regulate TE transcriptional levels, and what aging-associated molecular consequences emerge from perturbations in TE transcription. To begin to address these questions, we leveraged Weighted Gene Correlation Network Analysis (WGCNA) [28] in combination with differential analysis using limma [24] to identify aging-associated and TE-associated functional signatures (**Figure 2A**). In contrast to gene-level analyses, WGCNA identifies groups or modules of transcriptionally correlated, and often functionally related, transcripts. For each identified module, WGCNA produces a per-sample module eigengene (ME) - a single expression profile that summarizes the overall activity of that module of co-expressed genes. Thus, a gene-by-sample expression matrix is summarized as a module eigengene-by-sample matrix, enabling downstream analyses of associations between module eigengenes and variables of interest, such as age, using packages like limma [24]. By including both genes and TEs during network construction, candidate TE-interacting pathways can be inferred either from genes in modules with many TEs or from genes in modules most strongly anticorrelated to TE-containing modules.

**Figure 2.**
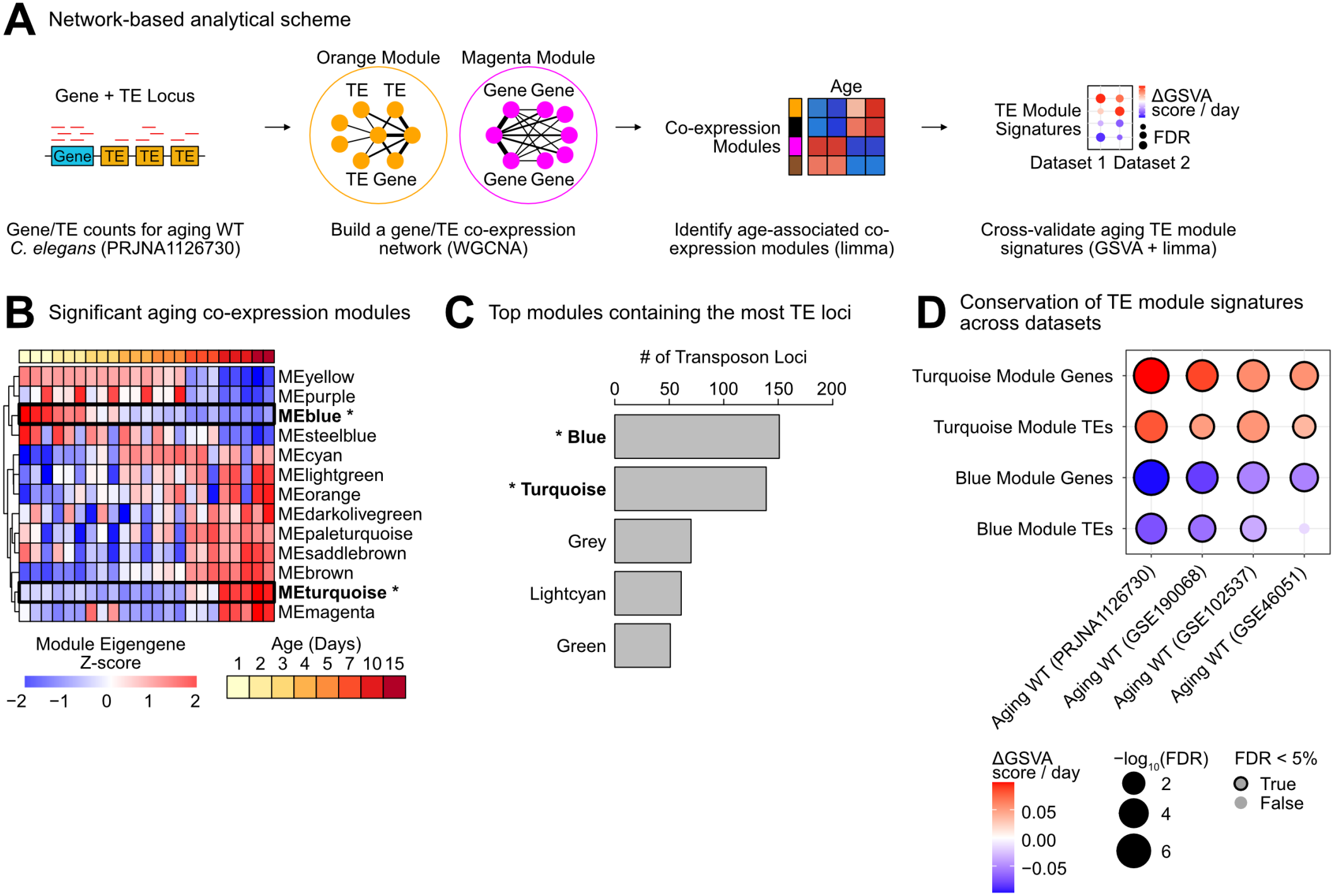
TE transcripts form highly correlated and age-associated network modules. **(A)** An analytical scheme for constructing a *C. elegans* whole-animal gene and TE transcriptional network to identify reproducible TE-associated and aging-associated network modules. **(B)** A module eigengene heatmap for significant (FDR < 5%) age-associated co-expression modules in a transcriptomic network built from study PRJNA1126730 using WGCNA. Rows represent modules and columns represent biological samples. A module’s relative expression profile, or module eigengene, in a given sample is represented as a row-wise z-score. N = 2-3 biological replicates per age group. **(C)** A bar plot showing the top five network modules containing the most TE loci. Significant age-associated modules are highlighted in bold. **(D)** A dot plot depicting cross-dataset age-associated changes in enrichment of the TE- and aging-associated module signatures highlighted in **(B)** and **(C)**. These signatures were identified in study PRJNA1126730 and then validated in three independent aging WT animal datasets (GSE190068, GSE102537, and GSE46051). The dot color represents the average change in a module signature’s GSVA enrichment score per day as estimated by limma, with positive values indicating increasing enrichment with age and negative values indicating decreasing enrichment with age. The dot size represents the -log_10_(FDR) with larger dots indicating stronger statistical significance. Black outlines around dots indicate significant (FDR < 5%) associations between module signature GSVA enrichment scores and age. FDR: False Discovery Rate, GSVA: Gene Set Variation Analysis, ME: Module Eigengene, TE: Transposable Element, WGCNA: Weighted Gene Co-expression Network Analysis, WT: Wild-type.

We applied WGCNA to construct a co-expression network comprising genes and TE loci from samples in study PRJNA1126730 [20] (**Figure 1B**). We opted to use this dataset for three reasons: (i) WGCNA requires a minimum number of samples to generate stable networks, and this study had the most number of samples within a broad age range, (ii) this study did not include samples older than the median survival age, which can introduce survivorship bias into the generated network, and (iii) animals were cultivated without any chemical interventions and so their transcriptomes may faithfully capture changes that occur during natural, chronological aging. Network construction with WGCNA yielded a network with 36 modules of co-expressed genes and TEs (Table S2A), 13 of which were significantly (FDR < 5%) associated with age (**Figure 2B**; Table S2B). Among modules significantly associated with age, MEblue - the module eigengene for the blue module - decreased with age, and MEturquoise - the module eigengene for the turquoise module - increased with age. The five modules containing the most TE loci were blue (151), turquoise (139), grey (70), light cyan (61), and green (51) (**Figure 2C**; Table S2C). Thus, the blue and turquoise modules are TE-associated and aging-associated modules. Because of our interest in the interactions between aging, TEs, and TE-associated transcriptional programs, we largely focus on the blue and turquoise modules in downstream analyses, though the remaining TE-associated modules may contain additional insights on age-independent TE regulatory or response programs.

To assess whether TE aging modules reflected general systems biology or study-specific features, we employed the GSVA and limma paradigm to test whether these module signatures behaved similarly with respect to age in three other datasets (GSE190068 [17], GSE102537 [16], GSE46051 [18]). Indeed, gene sets comprising genes and TEs from the positively age-associated turquoise module exhibited significantly (FDR < 5%) increasing GSVA enrichment scores with age in all three validation datasets (**Figure 2D**; Figure S3A; Table S2D-G). Conversely, gene sets comprising genes and TEs from the negatively age-associated blue module exhibited significantly decreasing GSVA enrichment scores with age in two validation datasets. In the third dataset (GSE46051), GSVA scores for the blue module gene set decreased significantly with age, whereas those for the blue module TE set showed a nonsignificant decrease with age. We note, however, that one major technical difference in this study was the use of heat-inactivated bacteria as a food source, which is known to alter aging trajectories and extend lifespan [29]. Here, we identify reproducible, functionally-interpretable, systems-level TE-associated transcriptomic signatures.

To define the functional roles aging-associated TE modules may play, we carried out tissue and functional enrichment analyses (**Figure 3A**). The blue module was significantly (q < 5%) enriched for genes expressed in tissues from diverse organ systems, such as muscle (e.g., anal depressor muscle, ventral left quadrant body wall muscle, and vulval muscle 1 [vm1]), reproductive system (e.g., gonad arm, hermaphrodite distal tip cell, and spermatheca), and digestive system (e.g., intestine) (**Figure 3B**; Table S2H). Functionally, these genes were significantly (FDR < 5%) enriched for GO terms and human Reactome pathways related to translation and translation regulation (e.g., translation, eukaryotic translation elongation, eukaryotic translation termination, and viral mRNA translation), metabolism (e.g., oxidative phosphorylation and aerobic respiration), and RNA surveillance (e.g., nonsense mediated decay (NMD) independent of the exon junction complex) (**Figure 3C-D**; Table SI-J). In contrast, the turquoise module was significantly enriched for genes expressed in diverse neuronal classes, including sensory neurons (ASK), interneurons (PVR), and motor neurons (URA), with the strongest enrichment signal observed for amphid sensory neurons (e.g., “ASK”, “ASJ”, “ASI”) (**Figure 3E**; Table S2K). Functionally, these genes were significantly enriched for GO terms related to neuronal function (e.g., plasma membrane bounded cell projection organization, G protein-coupled receptor signaling pathway, sensory perception of chemical stimulus, neuron differentiation, and neurogenesis) (**Figure 3F**; Table S2L).

**Figure 3.**
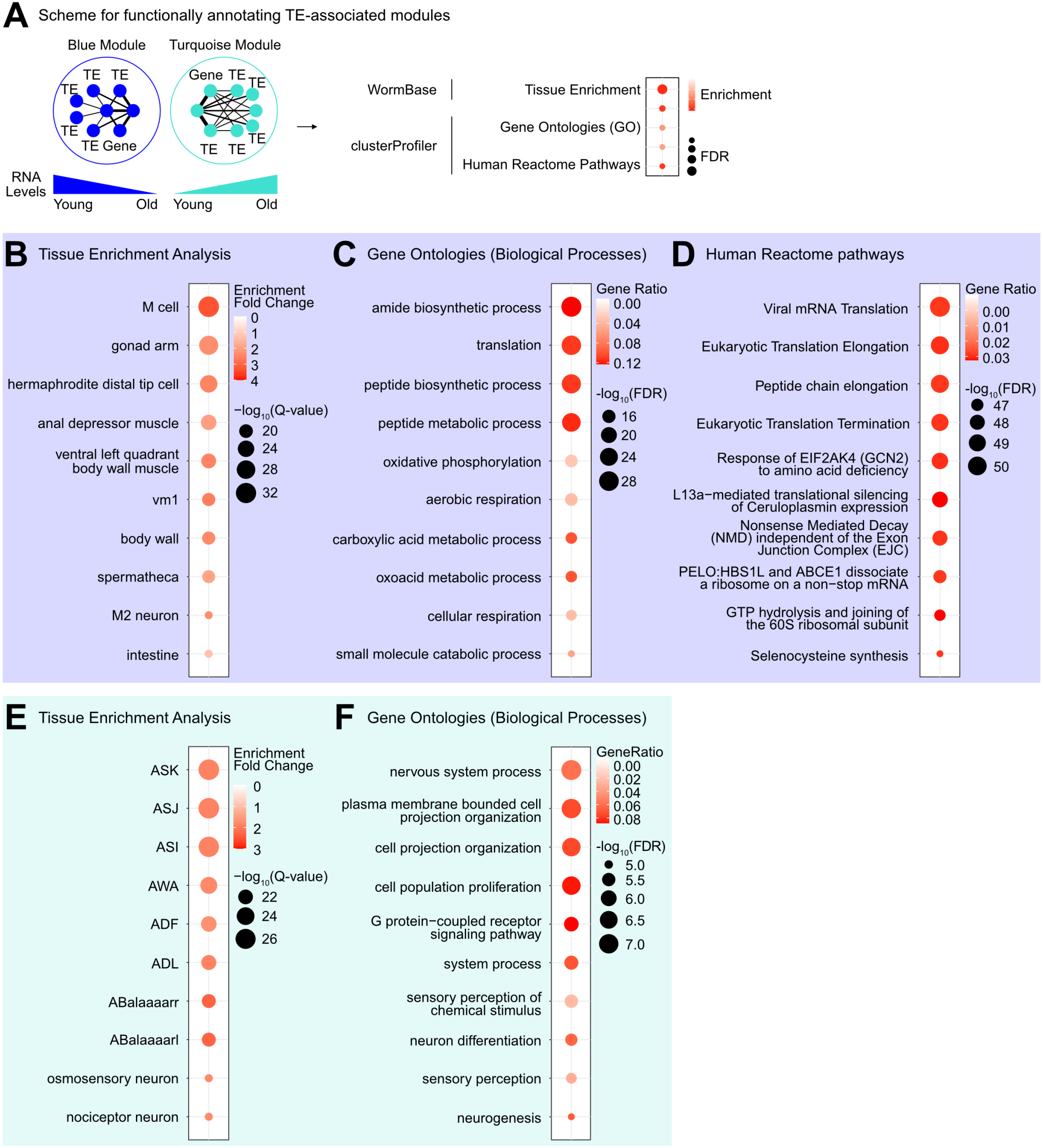
Aging-associated TE network modules are enriched for proteostasis, RNA surveillance, and neuronal signatures. **(A)** Scheme for conducting tissue and functional enrichment analyses of top aging-associated TE modules. Dot plots highlighting significantly enriched **(B)** tissue signatures (q-value < 5%), **(C)** GO biological processes (FDR < 5%), and **(D)** human Reactome pathways in the blue co-expression network module. Also shown are dot plots highlighting significantly enriched **(E)** tissue signatures (q-value < 5%) and **(F)** GO biological processes (FDR < 5%) in the turquoise co-expression network module. FDR: False Discovery Rate, GO: Gene Ontology, TE: Transposable Element.

In addition, we also carried out tissue and functional enrichment analyses on modules most strongly anti-correlated to the blue and turquoise modules (Figure S4A). Specifically, MEblue was most strongly anticorrelated to MEbrown (biweight midcorrelation = -0.90), which significantly increased with age, and MEturquoise was most strongly anticorrelated to MEyellow (biweight midcorrelation = -0.94), which significantly decreased with age (**Figure 2B**; Table S2M). The brown module was significantly enriched for genes associated with somatic gonadal and uterine tissues and cell types (e.g., “ut1”, “ut2”, “ut3”, “uv2”, spermathecal-uterine junction, and gonadal primordium), as well as for GO terms and Reactome pathways related to RNA processing (e.g., ncRNA processing, RNA splicing, rRNA processing, and processing of capped intron-containing pre-mRNA) (Figure S4B-D; Table S2N-P). Finally, the yellow module was significantly enriched for genes expressed in diverse tissues and tissue systems, including intestine, hypodermis (e.g., “hyp12”), the muscular system, germline and reproductive tissues (e.g., germline precursor cell), and some neurons (Figure S4E; Table S2Q). Functionally, these genes were significantly enriched for GO terms and Reactome pathways related to metabolic processes (e.g., pyruvate metabolic process and glucose metabolic process) and specific cellular stress response pathways (e.g., KEAP1-NFE2L2 pathway and p53-dependent G1 DNA damage response) (Figure S4F-G; Table S2R-S). These results highlight associations between TE transcriptional programs and functional programs involved in proteostasis, metabolism, and neuronal activity. The opposing modules therefore place TE remodeling at the intersection of age-sensitive proteostasis, metabolic, RNA-processing, and neuronal programs rather than within a single global silencing pathway.

### Proteostasis and RNA surveillance genes influence the aging-associated TE transcriptional landscape

The associations between TE transcriptional levels and expression of genes involved in aging-associated pathways related to proteostasis, RNA surveillance, and RNA processing can arise if these pathways serve as (i) upstream regulators of TE transcription or as (ii) response programs downstream of perturbations in TE transcription. To assess the former possibility, we checked the module membership for a few hand-selected genes with known TE-regulating properties. We found *hrpc-1*, the *C. elegans* ortholog of mammalian *HNRNPC* (heterogeneous nuclear ribonucleoprotein C) and a recently characterized regulator of TE mobilization in somatic cells [1], present in the blue module (Table S2A), and its transcriptional levels significantly (FDR < 5%) decreased with age (Figure S5A; left panel). We also found the helicase *eri-7*, the *C. elegans* ortholog of human *MOV10* that works with ADARs [adenosine deaminases acting on double-stranded RNA] to silence LTR transposons [9], present in the turquoise module (Table S2A), and its transcriptional levels significantly increased with age (Figure S5B; right panel). These observations suggest that TE-associated modules may harbor TE regulating properties.

We next sought to identify novel candidate regulators of the aging-associated TE transcriptional landscape by re-analyzing publicly available datasets with gene perturbations in pathways identified in our functional enrichment analyses (**Figure 4A**). We first focused on phenylalanyl-tRNA synthetase *fars-1*, which (i) has the canonical role of attaching phenylalanine to its tRNA and thus plays an important role in proteostasis, (ii) was recently identified as a regulator of double-stranded RNAs [30], which can arise from transposon loci, and (iii) was assigned to our blue network module (Table S2A), and its transcriptional levels significantly decrease with age (**Figure 4B**). Downregulation of *fars-1* transcription by RNA interference (RNAi) (GSE309188 [30]), which mirrors the downregulation of *fars-1* that occurs with chronological aging, induced significant transcriptional upregulation of 442 TE loci and transcriptional downregulation of 270 TE loci (**Figure 4C**; Table S3A). We also employed GSVA and limma to assess responses of our previously defined whole-animal TE-WormAge and TE module signatures to *fars-1* knockdown. We observed that gene sets comprising TE-WormAge loci upregulated and downregulated with age exhibited significantly (FDR < 5%) higher and lower GSVA enrichment scores, respectively, in *fars-1* RNAi-treated animals (**Figure 4D**; Table S3B). Similarly, gene sets comprising genes and TEs from the positively age-associated turquoise module exhibited significantly higher GSVA enrichment scores in *fars-1* RNAi-treated animals; gene sets comprising genes and TEs from the negatively age-associated blue module exhibited significantly lower GSVA enrichment scores (**Figure 4D**; Table S3C). These results demonstrate that *fars-1* knockdown recapitulates TE transcriptional changes observed during chronological aging. This perturbational concordance prioritizes *fars-1*-linked proteostasis and double-stranded RNA control as a candidate upstream node in age-dependent TE remodeling.

**Figure 4.**
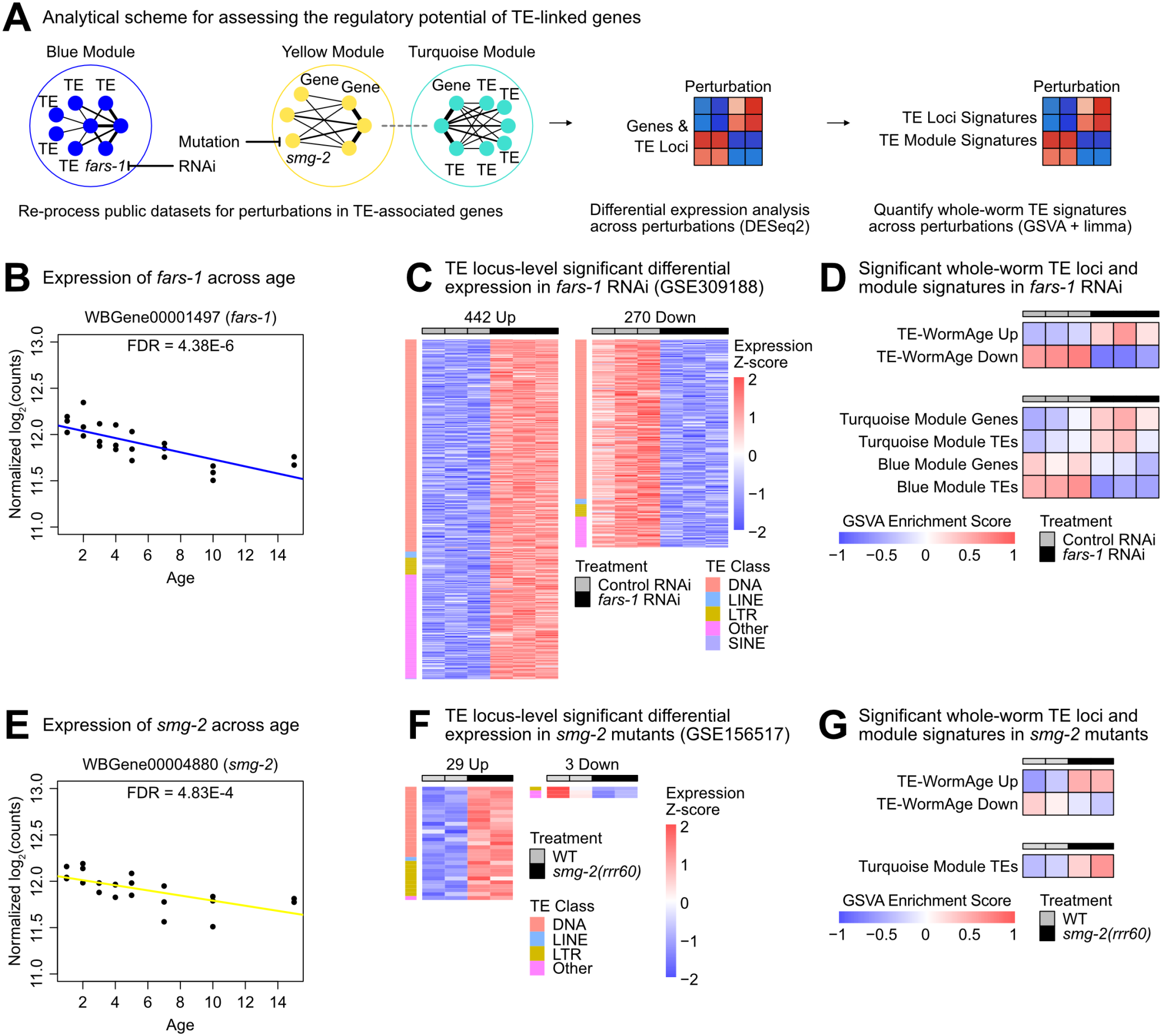
*fars-1* and *smg-2* putatively regulate the aging-associated TE transcriptional landscape. **(A)** An analytical scheme for using publicly available datasets to assess the TE regulatory potential of genes in aging-associated and TE-associated modules. **(B)** A scatterplot for *fars-1* gene counts across age in study PRJNA1126730, from which the co-expression network was constructed. The statistical significance of the association between *fars-1* expression and age was assessed using DESeq2, and the corresponding FDR is shown. For visualization purposes only, a linear regression of normalized log_2_(gene counts) versus age is shown. N = 2-3 biological replicates per age group. **(C)** Heatmaps for significant (FDR < 5%) differentially expressed TE loci in whole animals treated with *fars-1* versus control RNAi in study GSE309188. The relative transcript levels are represented as row-wise expression z-scores. N = 3 biological replicates per group. **(D)** Heatmaps depicting significant (FDR < 5%) *fars-1* RNAi-associated changes in enrichment of whole-animal TE-WormAge and TE network module signatures. Colors correspond to unscaled, per-sample signature GSVA enrichment scores. Positive and negative GSVA scores indicate relative enrichment and depletion of a signature, respectively. **(E)** A scatterplot for *smg-2* gene counts across age in study PRJNA1126730. The statistical significance of the association between *smg-2* expression and age was assessed using DESeq2, and the corresponding FDR is shown. For visualization purposes only, a linear regression of normalized log_2_(gene counts) versus age is shown. N = 2-3 biological replicates per age group. **(F)** Heatmaps for significant (FDR < 5%) differentially expressed TE loci in *smg-2(rrr60)* mutants versus WT whole animals in study GSE156517. The relative transcript levels are represented as row-wise expression z-scores. N = 2 biological replicates per group. **(G)** Heatmaps depicting significant (FDR < 5%) *smg-2* mutant-associated changes in enrichment of whole-animal TE-WormAge and TE network module signatures. Colors correspond to unscaled, per-sample signature GSVA enrichment scores. FDR: False Discovery Rate, GSVA: Gene Set Variation Analysis, LINE: Long INterspersed Element, LTR: Long Terminal Repeat, SINE: Short INterspersed Element, TE: Transposable Element, WT: Wild-type.

Since we also observed a connection between TE transcriptional levels and RNA surveillance pathways, we next focused on characterizing the impact of perturbing nonsense mediated decay (NMD) on the TE transcriptional landscape. Surprisingly, although NMD pathway genes were enriched in the blue network module, core NMD factor and RNA/DNA-dependent helicase and ATPase *smg-2* was assigned to the yellow module, and its transcriptional levels significantly decreased with age (**Figure 4E**). Since MEyellow was strongly anticorrelated to MEturquoise, we nonetheless proceeded to assess whether the yellow module may harbor TE-regulating genes. In *smg-2(rrr60)* mutant animals compared to WT controls (GSE156517 [31]), 29 TE loci were significantly (FDR < 5%) upregulated, and 3 loci were significantly downregulated (**Figure 4F**; Table S3D). Employing the GSVA and limma paradigm, we observed that gene sets comprising TE-WormAge loci upregulated and downregulated with age exhibited significantly higher and lower GSVA enrichment scores, respectively, in *smg-2(rrr60)* mutant animals compared to WT controls (**Figure 4G**; Table S3E). Similarly, the gene set comprising TEs from the positively age-associated turquoise module exhibited significantly higher GSVA enrichment scores in *smg-2(rrr60)* mutant animals compared to WT controls (**Figure 4G**; Table S3F). These results demonstrate that *smg-2* perturbation also partially recapitulates TE transcriptional changes observed during chronological aging. Together with the *fars-1* analysis, these data move beyond correlation to identify separable RNA-quality-control pathways whose disruption is sufficient to reproduce components of the aging TE transcriptional state.

### The TE transcriptional landscape is heterogeneously remodeled with aging in a cell- and tissue-specific manner

Given the enrichment of the turquoise network module for genes expressed in neuronal cell populations and involved in neuronal functions, we next sought to assess whether TE transcriptional changes with age were more pronounced in neurons. More generally, we took this as an opportunity to define TE transcriptional signatures at the cell-specific or tissue-specific level (**Figure 5A**), which is a current gap in the field. To do so, we re-reprocessed a *C. elegans* single nuclei RNA-sequencing (snRNA-seq) dataset encompassing WT and mutant animals at days 1, 6, 12, and 14 of adulthood (GSE229022) [32]. Since standard single cell RNA-sequencing (scRNA-seq) pipelines like Cell Ranger [33] typically ignore transposable elements during quantification, we employed the SoloTE tool [34] to quantify gene and TE expression, at both the subfamily and locus levels. As a quality control step, we first used Seurat v5.3.0 [35] to visualize cell clusters on a Uniform Manifold Approximation and Projection (UMAP) plot using the previously published [32] cell-type and tissue-type annotations overlayed on our new gene quantifications (Figure S6A). Additionally, we were able to recover many of the major, previously published [32] cell-type and tissue-type gene markers (Figure S6B; Table S4A). These results highlight the fidelity of our alternative quantification approach through the recovery of known cell-specific and tissue-specific signatures.

**Figure 5.**
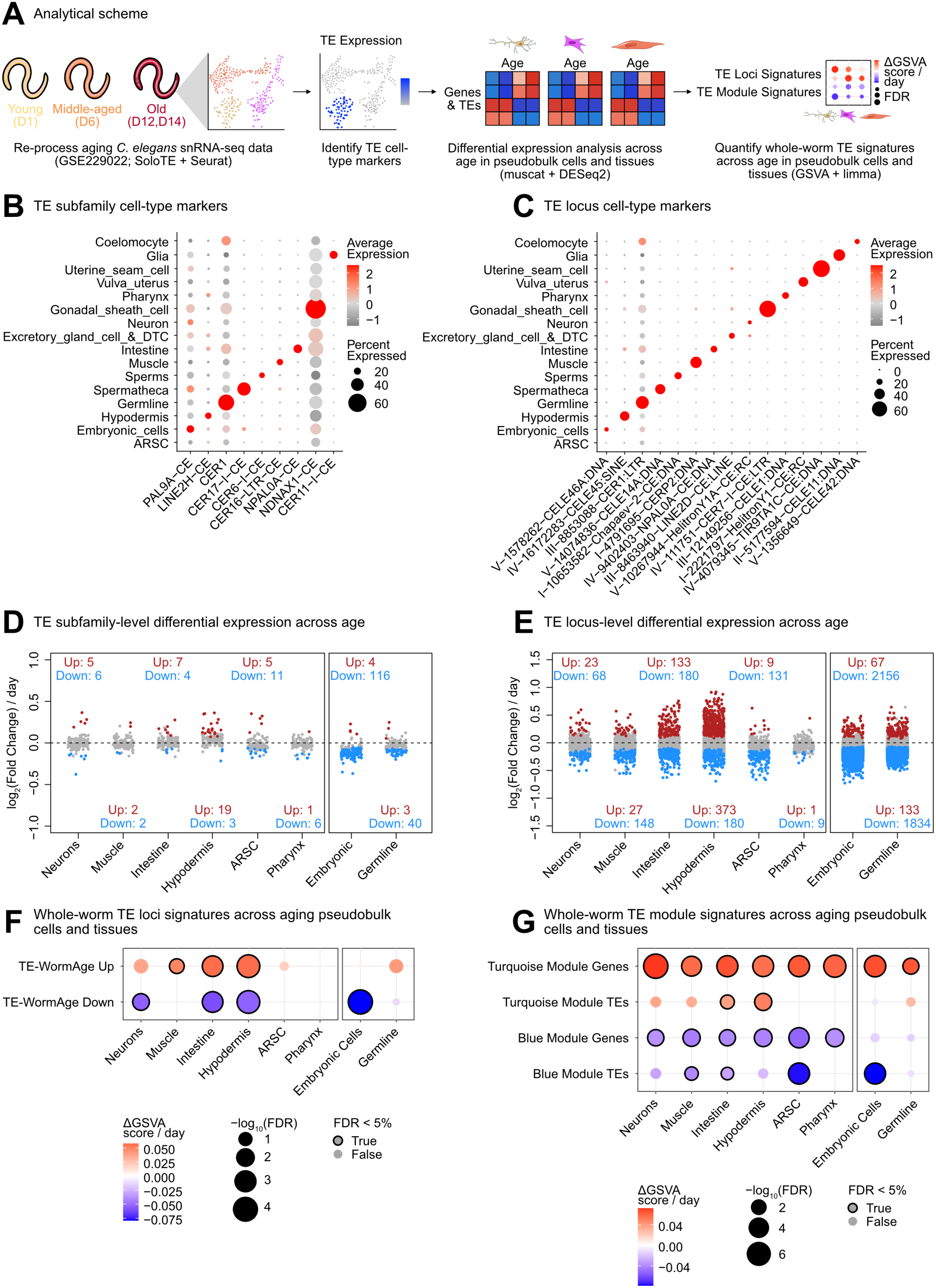
The TE transcriptional landscape is remodeled in aging *C. elegans* cells and tissues. **(A)** An analytical scheme for defining cell- and tissue-specific TE markers and quantifying differences in TE transcriptional levels across age in *C. elegans* cells and tissues using single-nuclei RNA sequencing (snRNA-seq) from study GSE229022. Dot plots highlighting significant (adjusted p-value < 1E-10) and tissue-unique TE **(B)** subfamily-level and **(C)** locus-level cell-type and tissue-type markers. The dot color represents the scaled average expression of a given marker in a given cell-type or tissue-type. The dot size represents the percentage of cells expressing a marker. Strip charts highlighting significant (FDR < 5%) differentially expressed TE **(D)** subfamilies and **(E)** loci across age in pseudobulk cells and tissues from WT animals. Red dots represent TEs with significantly higher transcript levels with age, blue dots represent TEs with significantly lower transcript levels with age, and grey dots represent TEs with no significant differences with age. For each pseudobulk cell or tissue, four age groups (days 1, 6, 12, and 14 of adulthood) were analyzed with N = 3 biological replicates per group. Dot plots depicting age-associated changes in enrichment of whole-animal **(F)** TE-WormAge and **(G)** TE network module signatures across pseudobulk cells and tissues from WT animals. The dot color represents the average change in a signature’s GSVA enrichment score per day as estimated by limma, with positive values indicating increasing enrichment with age and negative values indicating decreasing enrichment with age. The dot size represents the -log_10_(FDR) with larger dots indicating stronger statistical significance. Black outlines around dots indicate significant (FDR < 5%) associations between TE signature GSVA enrichment scores and age. FDR: False Discovery Rate, GSVA: Gene Set Variation Analysis, TE: Transposable Element, WT: Wild-type.

Using our new quantifications, we next sought to define TE subfamily-based and TE locus-based cell-type and tissue-type markers (**Figure 5B-C**; Table S4B-C). Cell-type differences are known to be blurred using higher-order quantifications (like at the subfamily level) compared to locus-level quantifications [36]. Consistent with this notion, we were able to identify significant (adjusted p-value < 1E-10) cluster-unique TE subfamily markers for 9 cell-/tissue-types and TE locus markers for 15 cell-/tissue-types. Though all of these markers were significantly associated with a single cell-type or tissue, subfamily-level markers, like *NDNAX1-CE* for gonadal sheath cells and *PAL9A-CE* for embryonic cells, exhibited more low-level expression in other cell-types and tissues compared to locus-level markers for the same tissues. These results identify TEs that demarcate cell and tissue identities, highlighting cell type-specific and tissue-specific TE transcriptional control.

Next, we used muscat v1.16.0 to generate transcriptomic profiles for pseudobulk cell-types and tissues in WT animals and carried out differential expression analysis with respect to age using DESeq2 v1.42.1 [37] (**Figure 5D-E**; Figure S7A; Table S4D-S). Though the total number of TE subfamilies is lower than the total number of TE loci, statistically significant (FDR < 5%) age-associated differences in TE transcriptional levels were more pronounced at the locus level, mirroring the differences observed between TE subfamilies and TE loci in the cell marker analysis. At the subfamily level, the transcriptional levels for only a few subfamilies changed with age in both directions for most tissues. The hypodermis had the most TE subfamilies (19) with higher transcriptional levels in old age, and embryonic (116) and germline (40) cells had the most TE subfamilies with lower transcriptional levels in old age. At the locus level, we identified 23 transcriptionally elevated and 68 transcriptionally reduced TEs in neurons, 27 elevated and 148 reduced TEs in muscle cells, 133 elevated and 180 reduced TEs in intestinal cells, 373 elevated and 180 reduced TEs in hypodermal cells, 9 elevated and 131 reduced TEs in ARSC (age-related stressed cells), and 1 elevated and 9 reduced TEs in pharyngeal cells. We also detected 67 elevated and 2156 reduced TEs in embryonic cells and 133 elevated and 1834 reduced TEs in germline cells, though these differences may also reflect compositional changes that occur with age, as the cells sampled in older animals are not the same cells sampled in younger animals. These results demonstrate that TEs are heterogeneously transcriptionally altered with aging in both germline and somatic cells and tissues in a cell-specific and tissue-specific manner.

Finally, we used the GSVA and limma analytical paradigm to assess how our whole-animal TE-WormAge and TE module signatures changed with age in individual cell-types and tissues from WT animals. Gene sets comprising TE-WormAge loci upregulated with age exhibited significantly (FDR < 5%) increasing GSVA enrichment scores with age in muscle, intestinal, and hypodermal cells (**Figure 5F**; Figure S7B; Table S4T-AA). Conversely, gene sets comprising TE-WormAge loci downregulated with age exhibited significantly decreasing GSVA enrichment scores with age in neuronal, intestinal, hypodermal, and embryonic cells. To note, the most profound decrease was seen in embryonic cells, though, again, transcriptional changes in germline and embryonic cells may reflect compositional differences rather than cell-intrinsic differences. For systems-level signatures, gene sets comprising genes from the positively age-associated and neuronal feature-enriched turquoise module exhibited significantly increasing GSVA enrichment scores with age across all cell-types and tissues, with the largest effect size and strongest statistical evidence in neurons (**Figure 5G**; Figure S7C; Table S4AB-AI). Diverging from genes in the same module, gene sets comprising TEs from the turquoise module exhibited significantly increasing GSVA enrichment scores with age only in intestinal and hypodermal cells, and a non-significant upward trajectory of enrichment scores with age in neurons. Next, gene sets comprising genes from the negatively age-associated blue module exhibited significantly decreasing GSVA enrichment scores with age across all cells and tissues, except embryonic and germline cells. Again diverging from genes in the same module, gene sets comprising TEs from the blue module exhibited significantly decreasing GSVA enrichment scores with age in muscle, intestinal, ARSC, and embryonic cells, with ARSC and embryonic cells exhibiting the strongest effect size with age. These findings demonstrate that aging-associated TE signatures identified in whole animals reflect combinatorial changes observed in individual cells and tissues. The partial tissue partitioning of these signatures explains why whole-animal averages obscure biologically coherent TE trajectories and argues for cell-context-aware models of TEs in aging.

### A proof-of-principle TE transcriptomic clock predicts chronological aging

Given the reproducible associations between aging and TE transcriptional levels at both the organismal and individual cell and tissue levels, we next sought to assess whether TE transcriptional levels could be used to predict chronological age, and potentially serve as indicators of biological aging, through the development of a proof-of-principle *C. elegans* TE transcriptomic clock (**Figure 6A**). For model training, we used transcriptomic data for 42 WT whole-animals from diverse datasets we were initially probing for TE transcriptional responses to longevity interventions (PRJNA1126730 [20], GSE36041 [38], GSE119485 [39], PRJNA759704 [40], and GSE110843) (Table S5A). Because our collection of publicly available datasets containing samples from multiple age groups was limited, we opted to reserve most of these datasets for external validation of our model instead of using them for model training (Table S5B). Combining elastic net regression with nested cross validation, out-of-fold age predictions showed strong agreement with chronological age, with a Pearson correlation coefficient of r = 0.96, predictive R^2^ = 0.91, and a mean absolute error (MAE) of 1.01 days (**Figure 6B**). We subsequently trained a final LASSO model on the complete training dataset, retaining 24 TE loci with nonzero regression coefficients (Table S5C).

**Figure 6.**
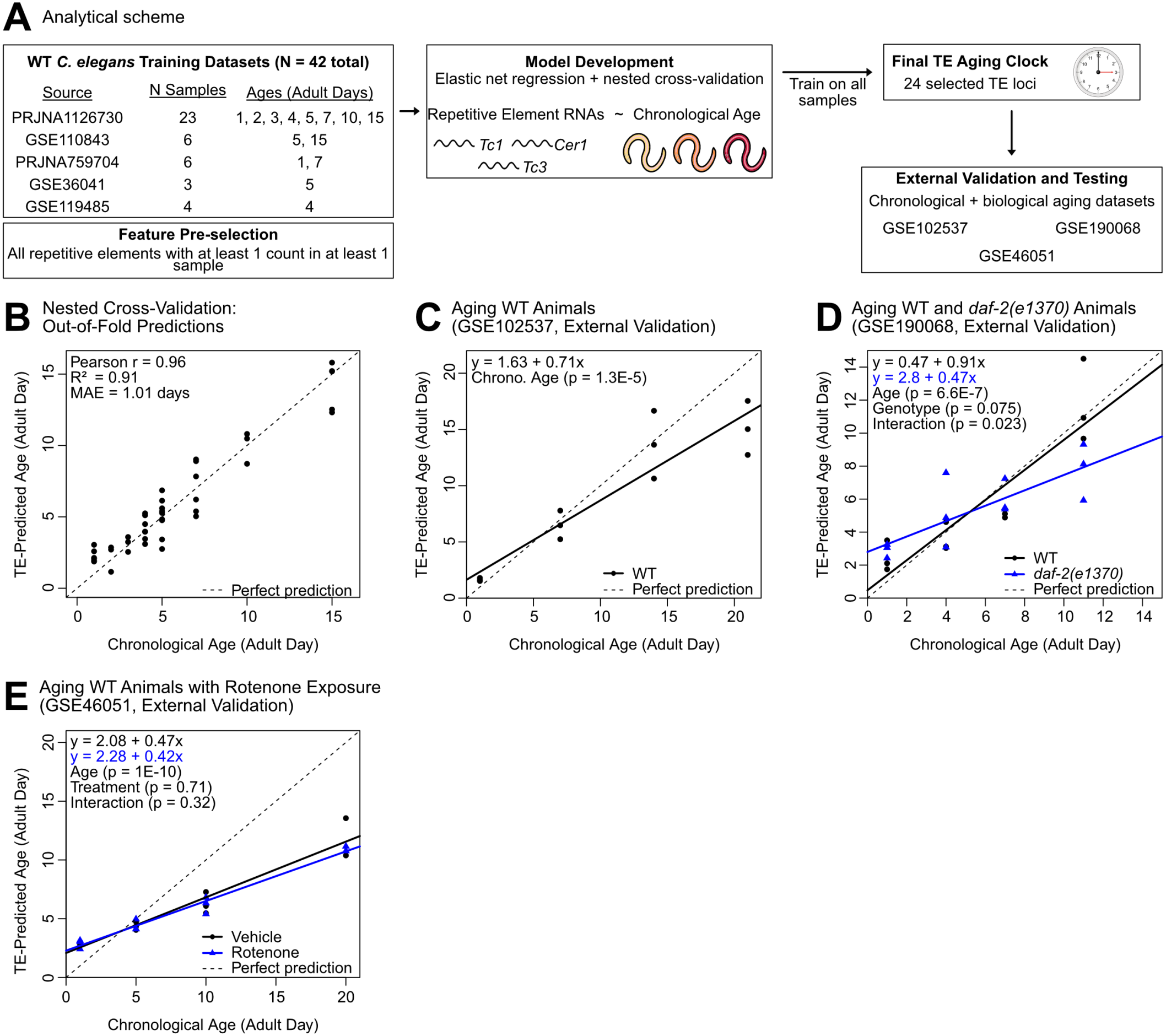
A proof-of-principle TE transcriptomic clock predicts aging. **(A)** A scheme highlighting major steps in the construction of a TE-based aging clock, including dataset and feature selection, model development, and external validation and testing of the final frozen model. **(B)** A scatterplot comparing chronological and predicted ages for samples held out during nested cross-validation in the model development process. **(C)** A scatterplot comparing chronological and predicted ages for WT animals from an independent RNA-seq dataset (GSE102537) using the final frozen TE aging clock. The association between predicted and chronological age was assessed using linear regression (Predicted Age ∼ Chronological Age), with p < 0.05 considered statistically significant. Four age groups were analyzed, with N = 3 biological replicates per age group. The solid line represents the fitted linear regression, while the dashed line indicates perfect agreement between predicted and chronological age. **(D)** A scatterplot comparing chronological and predicted ages for WT (black) and *daf-2(e1370)* (blue) animals from an independent RNA-seq dataset (GSE190068) using the final frozen TE aging clock. Associations between predicted age, chronological age, and genotype were assessed using linear regression (Predicted Age ∼ Chronological Age x Genotype), with p < 0.05 considered statistically significant. The age term measures the association between predicted and chronological age in WT animals, while the genotype term measures the difference in predicted age between genotypes at chronological age zero (Day 0 of adulthood). The interaction term assesses differences in the rate of change in predicted age with chronological age between genotypes. Four age groups were analyzed for each genotype, with N = 3 biological replicates per age group. The black and blue solid lines represents the fitted linear regressions for WT and *daf-2(e1370)* animals, respectively, while the dashed line indicates perfect agreement between predicted and chronological age. **(E)** A scatterplot comparing chronological and predicted ages for vehicle-treated (black) and rotenone-treated (blue) WT animals from an independent RNA-seq dataset (GSE46051) using the final frozen TE aging clock. Associations between predicted age, chronological age, and treatment were assessed using linear regression (Predicted Age ∼ Chronological Age x Treatment), with p < 0.05 considered statistically significant. The age term measures the association between predicted and chronological age in vehicle-treated animals, while the treatment term measures the difference in predicted age between treatments at chronological age zero (Day 0 of adulthood). The interaction term assesses differences in the rate of change in predicted age with chronological age between treatments. Four age groups were analyzed for each treatment, with N = 2-3 biological replicates per age group. The black and blue solid lines represents the fitted linear regressions for vehicle- and rotenone-treated animals, respectively, while the dashed line indicates perfect agreement between predicted and chronological age. MAE: Mean Absolute Error, TE: Transposable Element, WT: Wild-type.

Next, we assessed the robustness of our TE clock and examined its ability to detect differences in biological aging by applying our clock to several chronological aging and longevity intervention datasets (Table S5B). Firstly, we applied our clock to chronologically aged animals at days 1, 7, 14, and 21 of adulthood (GSE102537) [16] (**Figure 6C**). Linear regression analysis of TE-predicted age against chronological age identified a significant (p = 1.3E-5) association between the two variables, with TE-predicted age increasing by 0.71 days for every unit increase in chronological age. Notably, animals at days 1, 7, and 14 of adulthood exhibited TE-predicted ages that fell along the perfect prediction dashed line, whereas animals at day 21 of adulthood exhibited TE-predicted ages only slightly higher than TE-predicted ages at day 14. Thus, these results demonstrate that the predictive performance of our TE clock extends to an independent dataset not used during model training.

Secondly, we applied our clock to another dataset of chronologically aged WT and *daf-2* mutant animals at days 1, 4, 7, and 11 of adulthood (GSE190068) [17] (**Figure 6D**). Again, linear regression analysis identified a significant (p = 6.6E-7) association between TE-predicted age and chronological age in WT animals, with TE-predicted age increasing by 0.91 days for every unit increase in chronological age. As such, TE-predicted ages for WT animals from all age groups again fell near the perfect prediction dashed line. This analysis also identified a significantly lower rate of increase in TE-predicted age in *daf-2* mutant animals compared to WT controls (p = 0.023), consistent with their well-established longevity phenotype. These results further demonstrate the applicability of our clock to independent datasets and suggest its potential to detect differences in biological aging.

Finally, we applied our clock to a third dataset encompassing WT animals at days 1, 5, 10, and 20 of adulthood treated with either vehicle (dimethyl sulfoxide [DMSO]) or lifespan-extending amounts of rotenone (GSE46051) [18]. Linear regression identified a significant (p = 1.0E-10) association between TE-predicted age and chronological age in vehicle-treated WT animals, with TE-predicted age increasing by 0.47 days for every unit increase in chronological age. We found no significant differences in the rates of increase in TE-predicted age between the two groups (**Figure 6E**). In contrast to the other two validation studies, the TE-predicted age trajectories for all animals deviated sharply from the perfect prediction dashed line, with differences especially pronounced at days 10 and 20 of adulthood, where TE-predicted ages were about half the chronological ages. Notably, all animals were exposed to DMSO and fed heat-inactivated bacteria, the latter of which is known to alter aging trajectories and extend lifespan [29]. Thus, observed deviations could reflect changes in biological aging associated with the experimental conditions, including bacterial inactivation, or effects of DMSO exposure and other experimental variables on TE transcription independently of aging. These results demonstrate that TE transcriptional profiles can predict chronological age and suggest that TE-predicted age may also capture aspects of biological aging. Together, the clock’s response to *daf-2* mutations and its context-dependent deviations from chronological age highlight the potential of TE transcriptional profiles to provide a framework for investigating how genetic interventions and environmental conditions influence the relationship between chronological and biological aging.

## DISCUSSION

This study reveals an aging-associated TE transcriptome that is reproducible yet fundamentally heterogeneous. Across independent cohorts, individual TE loci increased or decreased with age, and the direction and magnitude of change depended on TE identity, genomic context, and tissue. This result challenges a prevailing shorthand in which aging is equated with uniform TE derepression. Instead, our data support a model in which aging reorganizes the repetitive transcriptome through the combined effects of locus-specific regulation, host-gene transcription and RNA processing, tissue composition, and cell-state change. The resulting structure is biologically informative: it defines a cross-cohort TE-WormAge signature, connects TE programs to conserved aging pathways, and supports an independently validated TE-based aging clock.

Bidirectional remodeling has important mechanistic implications. Age-related erosion of heterochromatin can release selected elements, and genetic maintenance of repressive chromatin suppresses TE activation and extends lifespan in *D. melanogaster* [2]. In *C. elegans*, however, age-dependent H3K9me3 changes are region-specific, and only a subset of repetitive elements becomes strongly induced [41]. Moreover, reducing active TE families extends *C. elegans* lifespan [5], indicating that specific elements can influence aging even when the TE transcriptome as a whole does not move in one direction. The TE loci that decline with age are equally informative: they may report loss of the cell types in which they are expressed, reduced transcription from neighboring or hosting genes, enhanced RNA turnover, or active repression. Determining whether age-decreased TE transcripts are protective, functional, or simply contextual markers will require locus-specific perturbation rather than aggregate measurements.

Genomic context provides one explanation for the observed heterogeneity. Many age-responsive loci overlapped introns or exons, whereas a substantial fraction was intergenic. Reads assigned to genic TEs may represent autonomous TE RNA, retained introns, TE exonization, or host transcripts that contain repetitive sequences. Both intron retention and transcriptional readthrough increase during aging and senescence and can drive apparent TE expression [10, 13]. Intergenic signals are more consistent with autonomous promoters, nearby cryptic initiation, or readthrough from adjacent genes, but they do not by themselves establish mobilization. Thus, TE transcript abundance should not be interpreted as equivalent to transposition. Long-read sequencing, nascent-RNA profiling, 5′- and 3′-end mapping, and matched insertion assays will be needed to distinguish full-length autonomous transcripts from host-derived or incompletely processed RNA.

The co-expression network places TE remodeling within core systems that fail during aging. The age-decreased blue module linked TEs to translation and proteostasis, oxidative phosphorylation, and nonsense-mediated decay (NMD), whereas the age-increased turquoise module linked TEs to neuronal and sensory programs. Perturbing *fars-1* or *smg-*2 reproduced distinct components of the age-associated TE state, providing evidence that proteostasis and RNA surveillance can act upstream of TE transcript abundance. This is consistent with the observation that heat shock remodels the *C. elegans* non-coding RNA transcriptome, including repetitive elements, through mechanisms that include (i) transcriptional readthrough of genes into neighboring TEs and (ii) direct binding of Heat Shock Elements in TE promoters by master transcriptional regulator Heat Shock Factor 1 (HSF-1) [42]. The observed results with *fars-1*, though, raise several questions. As a regulator of dsRNA levels [30], its reduction with age may promote an age-dependent accumulation of TE dsRNAs, which may drive age-dependent ADAR-mediated editing of TE transcripts [43]. Future work should aim to characterize high-confidence, reproducible ADAR-edited sites and editing frequency trajectories across age at the bulk and single-cell levels, characterize the impact of TE dsRNA accumulation on genic dsRNA editing and homeostasis, and assess the consequences of tissue-specific TE dsRNA accumulation on whole-organism health.

The observed functional pathway and TE relationships may also be reciprocal and evolutionarily-conserved. Overexpressing the retrotransposons *Alu* [44] and *LINE-1* [45] in human fibroblasts drives context-dependent changes in translation, ribosomal RNA processing, NMD, and metabolic signatures similar to those observed in this study. Notably, transcriptomic and proteomic responses to *Alu*, a non-autonomous transposon, were characterized under conditions unfavorable to transposition – without the co-factors needed for transposition and using the consensus sequence for an evolutionarily old subfamily with limited inherent mobilization potential – suggesting that TE RNA is sufficient to drive widespread transcriptomic and proteomic remodeling partially mirroring aging, independent of transposition. More generally, TE-derived double-stranded RNA, cDNA, or aberrant translation products can engage stress and innate immune pathways [3, 46–48]; in senescent mammalian cells, *LINE-1* cDNA activates type I interferon and sustains inflammatory signaling [3]. Our findings therefore support a feedback model in which declining RNA and protein quality control alters TE-derived RNA, while TE products further increase surveillance and proteostatic demand.

This framework may be especially relevant to the neuronal associations identified here. Neurons are long-lived, post-mitotic cells that must maintain RNA and protein homeostasis over the lifetime of the animal, yet the strongest turquoise gene signal in neurons was not accompanied by significant upregulation of the turquoise TE signal in neuronal nuclei. The difference could reflect limited power, preferential capture of nascent nuclear RNA, inefficient detection of mature or cytoplasmic TE transcripts, or the fact that whole-animal neuronal signatures partly report non-cell-autonomous signaling. In this view, neuronal stress responses could function as an organismal ‘fire alarm’ that coordinates peripheral defenses, while TE changes arise most detectably in intestine and hypodermis. Alternatively, persistent neuronal transcripts, age-dependent loss of cell and tissue identity, and age-dependent shifts in cell recovery may create apparent discordance. Spatially resolved and cytoplasmic RNA measurements will be required to distinguish these possibilities.

The single-nucleus analysis also demonstrates why tissue resolution is essential. Whole-animal TE-WormAge and module signatures decomposed into different combinations of neuronal, muscle, intestinal, hypodermal, germline, embryonic, and age-related stressed-cell trajectories. Particularly large changes in germline and embryonic annotations may reflect altered cell composition rather than regulation within equivalent cells, a limitation that cannot be fully resolved in cross-sectional data. Nevertheless, concordant directions across bulk cohorts and multiple somatic tissues argue that the principal signatures are not generated by a single tissue or dataset. Future longitudinal or lineage-resolved experiments should pair cell abundance estimates with cell-intrinsic TE quantification and should test whether interventions shift the same loci within the same cell types.

TE-WormAge and the TE clock provide complementary readouts. TE-WormAge is an interpretable signature of loci that change concordantly across discovery cohorts, whereas the 24-locus model optimizes age prediction. The clock generalized to independent datasets and detected a reduced aging rate in long-lived *daf-2* mutant animals, consistent with the ability of transcriptomic clocks to separate biological from chronological age in *C. elegans* [14]. The observed lowered predictive capacity at the oldest ages may reflect sparse late-life training data, cohort-specific culture conditions, nonlinear late-life biology, or survivorship bias in which animals reaching advanced ages are biologically younger than their chronological peers. The lack of a detectable rotenone effect further cautions that a TE clock may capture selected dimensions of aging, potentially genome regulation, proteostasis, metabolism, and stress signaling, rather than all mechanisms that collectively influence longevity.

Several limitations define the next steps. The analyzed cohorts differed in age structure, laboratory, library preparation, read length, food source, chemical exposure, and use of 5-fluoro-2′-deoxyuridine (FUdR); each factor can affect both aging rate and TE quantification. Multi-mapping remains an intrinsic challenge, and locus-level estimates are least certain for young, highly similar copies [12]. Nuclear and bulk polyadenylated RNA also sample different RNA pools. Although replication across heterogeneous cohorts strengthens the generality of TE-WormAge, standardized prospective experiments are needed to calibrate effect sizes, distinguish diet-sensitive from invariant loci, and determine whether predicted age tracks lifespan and healthspan within individuals. Integrating short-read and long-read data can improve locus assignment [49], while matched chromatin, RNA processing, innate immune, and insertion measurements can distinguish regulatory cause from transcriptional consequence.

Together, these analyses revise the model of TE behavior in aging *C. elegans*. Our model demonstrates that aging does not simply result in a release of a homogeneous pool of repetitive transcripts; instead, it reshapes a structured TE landscape embedded in tissue identity, RNA processing, proteostasis, and neuronal signaling. That landscape is sufficiently reproducible to yield a portable molecular signature and sufficiently information-rich to predict age, which has potential application as a platform to understand variation in aging trajectories in mammals. By bringing the repetitive genome into systems-level aging analysis, TE-WormAge and the TE clock create a framework for testing which elements are biomarkers, which are effectors, which are compensatory, and which interventions preserve the genome-regulatory programs that support healthy longevity.

## METHODS

### Re-processing of publicly available bulk RNA-sequencing data

We leveraged several publicly available RNA-sequencing datasets for aging WT *C. elegans* (PRJNA1126730 [20], GSE190068 [17], GSE102537 [16], GSE46051 [18]) to characterize the effects of chronological aging on the transposable element transcriptome. We also leveraged publicly available *C. elegans* RNA-sequencing datasets for perturbations in *fars-1* (GSE309188 [30]) and *smg-2* (GSE156517 [31]) to assess their potential to regulate the transposable element transcriptome. Fastq files were first trimmed using fastp v0.24.1 [50] to (i) remove adapter sequences, (ii) remove reads with too many low quality bases, and (iii) remove reads shorter than 36 bases. The fastp quality reports for each sample were inspected after sample processing. Next, the WBcel235 *C. elegans* genome assembly and gene annotations were obtained from Ensembl release 115 [51]. The trimmed reads were aligned to this reference genome using STAR v2.7.10b [52] with the following parameters: outFilterMultimapNmax 100, winAnchorMultimapNmax 100, and outFilterMismatchNoverLmax 0.04. Finally, the TEtranscripts v2.2.3 and TElocal v1.1.1 [11] packages were employed to obtain gene and repetitive element subfamily counts or gene and repetitive element locus counts, respectively. The Ensembl gene annotations were used to define gene boundaries, and a pre-built repetitive element GTF file (hosted on the Hammell lab website (https://www.mghlab.org/software) and accessed on December 3 2025) was used to define repetitive element boundaries for the TEtranscripts quantification. For the TElocal quantification, the TEtranscripts GTF file was used to build the necessary TE index files using the TElocal_indexer script available on the same website. In both cases, chromosome names in the TE files were adjusted to match the nomenclature used in the gene annotations. Samples with low total mapping rates (< 60%), including one sample in PRJNA1126730, were omitted from all analyses.

Gene and repetitive element count files were loaded into R v4.3.3, which was used for all downstream analyses. To filter lowly expressed genes and repeats in each analysis, a counts per million (CPM) threshold corresponding to 10 reads in the median-length library was defined. Genes and repeats were kept for analysis if they were expressed at levels surpassing this CPM threshold in at least as many samples as the smallest group. DESeq2 v1.42.1 [37] was used to identify genes and repeats linearly associated with age, which was modeled as a continuous variable, or differentially expressed between treatment groups, using a significance threshold of FDR < 5%. After applying a variance-stabilizing transformation (VST), we visualized sample grouping patterns by performing multidimensional scaling (MDS) on the gene and TE expression matrices using a sample-to-sample distance metric based on Spearman’s rank correlation (1-Rho), which was provided to the ‘cmdscale’ R function. VST expression matrices were also used to generate heatmaps to visualize treatment- or age-associated transcriptional changes at the TE subfamily or locus levels. Our TE-based signature of chronological aging, TE-WormAge, was defined by identifying genes and TE loci that changed with consistent directionality across age in studies PRJNA1126730 and GSE190068, combining p-values from the two studies using the poolr v1.1-1 [53] implementation of Fisher’s method, calculating FDR-adjusted combined p-values, and choosing TEs with combined FDR < 5%. TE loci were annotated with genomic context (intronic, exon-overlapping, intergenic [≤ 5 kb], or intergenic [5-50 kb]) using bedtools v2.31.1 [54].

### Gene and TE co-expression network construction

Using the gene and TE locus variance-stabilized (VST) expression matrix for study PRJNA1126730, we performed weighted gene co-expression network analysis (WGCNA) [28] using the WGCNA v1.72-5 R package. We used the ‘blockwiseModules’ function to automate consensus network construction, specifying these parameters: corType = “bicor”, power = 20, networkType = “signed”, maxPOutliers = 0.05, maxBlockSize = 50000, TOMType = “signed”, mergeCutHeight = 0.20, deepSplit = 2, pamRespectsDendro = TRUE, minModuleSize = 30, and randomSeed = 90280. Module-module correlations were calculated using WGCNA’s biweight midcorrelation (bicor) function. Linear associations between module eigengenes (MEs) and age were assessed using limma v3.58.1 [24], with age modeled as a continuous variable. Empirical Bayes moderation was applied using the ‘eBayes’ function, and associations with an FDR < 5% were considered statistically significant.

### Tissue and functional enrichment analyses

Tissue enrichment analysis of selected WGCNA modules was performed using WormBase’s Enrichment Analysis tool [55], with all genes in the network serving as the background universe and a significant threshold of q < 5%. Functional enrichment analysis was performed using over-representation analysis (ORA) implemented in the R package clusterProfiler v4.10.1 [56]. Enrichment of Gene Ontology (GO) Biological Process (BP), Molecular Function (MF), and Cellular Component (CC) terms was assessed using the ‘enrichGO’ function with org.Ce.eg.db v3.18.0 as the annotation database and ‘WORMBASE’ as the key type. All genes in the network served as the background universe. GO terms with an FDR < 5% were considered statistically significant, and up to 10 of the most significant Biological Process terms were plotted. Additionally, enrichment of human Reactome pathways was assessed using the ‘enricher’ function. Reactome v97 pathway gene sets were obtained directly from Reactome (https://reactome.org) [57]. WormBase gene identifiers were mapped to human ortholog gene symbols using orthogene v1.8.0, with the ‘keep_popular’ strategy used to resolve non-one-to-one mappings between *C. elegans* and *Homo sapiens.* Genes without an assigned human ortholog retained their original Wormbase identifiers. All genes in the network, processed using the same ortholog-mapping procedure, served as the background universe. Reactome pathways with an FDR < 5% were considered statistically significant, and up to 10 of the most significant pathways were plotted.

### Gene set enrichment analyses

Gene set collections were formed for the TE-WormAge signature and for the top age- and TE-associated modules in our constructed WGCNA network. Sample-wise gene set enrichment scores were calculated using the GSVA (Gene Set Variation Analysis) v1.50.5 package in R, with variance-stabilized (VST) gene and TE expression matrices as input and using a Gaussian kernel. Associations between GSVA enrichment scores and treatment or age were assessed using limma v3.58.1 [24], with chronological age modeled as a continuous variable. Empirical Bayes moderation was applied using the ‘eBayes’ function, and associations with an FDR < 5% were considered statistically significant. Results were visualized as heatmaps displaying unscaled GSVA scores for statistically significant signatures or as dot plots displaying estimated differences in GSVA scores between treatment groups or estimated changes per day of age.

### Re-processing of publicly available snRNA-seq

We leveraged a publicly available single nuclei RNA-sequencing (snRNA-seq) dataset (GSE229022 [32]) that included aging WT and mutant *C. elegans* to characterize the effects of chronological aging on the cell- and tissue-specific transposable element transcriptomes. Reads were mapped to the WBcel235 *C. elegans* reference genome from Ensembl release 115 [51] using STARsolo v2.7.10b [58]. In addition to dataset-specific barcode and index parameters, the following alignment and output parameters were specified to support TE quantification: outFilterScoreMin 0, winAnchorMultimapNmax 100, outFilterMultimapNmax 100, outSAMmultNmax 1, outMultimapperOrder Random, runRNGseed 777, outSAMattributes NH HI nM AS CR UR CY UY CB UB GX GN sS sQ sM. Adapter clipping was performed using ‘clipAdapterType CellRanger4’, and barcode correction used ‘soloCBmatchWLtype 1MM_multi_Nbase_pseudocounts’. The ‘3M-february-2018’ barcode inclusion list was used to identify valid barcodes, and nucleus-containing droplets were identified using the ‘EmptyDrops_CR’ algorithm, with the expected number of cells set to 10,000. Count matrices were generated from these alignments using SoloTE v1.09 [34]. Because this version did not include a conversion script, the script provided with SoloTE v1.08 was used to convert ce11 Repeatmasker annotations [59], obtained from the UCSC Genome Browser (http://genome.ucsc.edu) [60], to SoloTE BED format. All downstream processing was performed in R v4.3.3.

Count matrices containing TE subfamily-level or locus-level counts were processed separately using the same workflow, with counts summed across sequencing runs belonging to the same sample. Only nuclei analyzed in the original publication [32] were retained, and all samples irrespective of genotype were used up to the cell marker identification step. Exclusion of nuclei annotated as ‘singleton’ reduced the dataset from 241,969 to 241,937 nuclei. Subsequent processing was performed using Seurat v5.3.0 [35], retaining features detected in at least three nuclei and retaining nuclei with at least 100 detected features. Because these nuclei had passed quality control in the original study, no additional filtering based on mitochondrial transcript fraction or total unique molecular identifier (UMI) count was applied.

Data were normalized using the ‘LogNormalize’ method, and the 2,000 most variable features were identified using the ‘vst’ selection method. Expression values were centered and scaled, with variation associated with mitochondrial transcript fraction regressed out. Principal component analysis (PCA) was performed, and the first 50 principal components were used for integration through ‘IntegrateLayers’ with the ‘RPCAIntegration’ method. Uniform Manifold Approximation and Projection (UMAP) was performed using the first 50 integrated dimensions, and nuclei were colored according to the cell-type and tissue-type annotations from the original study. Cell-type and tissue-type markers were identified using ‘FindAllMarkers’ on the RNA assay, comparing each annotated population with all remaining nuclei. Only positive markers were considered, with a minimum detection fraction of 10% in either comparison group and a log_2_ fold-change threshold of 0.25. Markers with an adjusted p-value < 1E-10 were considered statistically significant, and only TE markers that were significantly associated with a single cell-type or tissue-type were retained and visualized as dot plots. For the list of previously published [32] cell-type and tissue-type gene markers, all significant (adjusted p-value < 1E-10) cell-type and tissue-type associations, irrespective of tissue uniqueness, are in Table S4A. For the dot plot of published gene markers, all detectable markers were visualized, irrespective of thresholds in our analysis.

Pseudobulk expression profiles were generated for each cell- or tissue-type within each WT sample using muscat v1.16.0 [61]. Only cell- or tissue-types represented by at least 20 nuclei in every WT sample were retained for further analysis. Filtering of lowly expressed genes, differential expression analysis with respect to age, and multidimensional scaling (MDS) were performed separately for each cell- or tissue-type as described for bulk RNA-sequencing data, with an additional adjustment for sequencing platform. Specifically, sequencing platform was included as a covariate in the DESeq2 v1.42.1 [37] model to account for samples sequenced on two different platforms. Platform-associated effects were also removed from variance-stabilized (VST) expression matrices using the ‘removeBatchEffect’ function in limma v3.58.1 [24], while preserving the modeled effects of age. The resulting batch-corrected VST matrices were used for MDS and GSVA. Gene symbols were mapped to WormBase gene identifiers, and TE locus identifiers were converted from SoloTE to TElocal nomenclature. GSVA was then performed separately for each cell-type or tissue-type as described for bulk RNA-sequencing data.

### TE aging clock model construction and validation

We leveraged publicly available bulk RNA-sequencing datasets from WT *C. elegans* of different ages (PRJNA1126730 [20], GSE36041 [38], GSE119485 [39], PRJNA759704 [40], and GSE110843) to construct a proof-of-principle TE-based transcriptomic aging clock. Samples from these independent studies were combined to generate a training dataset comprising 42 biological samples spanning adult ages of 1-15 days. These datasets were originally selected to characterize TE expression during chronological aging and in response to longevity-altering interventions and were subsequently repurposed for clock development. Reads were trimmed using fastp v0.24.1 [50], aligned using STAR v2.7.10b [52], and quantified using TElocal v1.1.1 [11], as described above for bulk RNA-sequencing data. Alignment files from separate sequencing runs corresponding to the same biological sample were merged using samtools v1.19 [62] before quantification. Count matrices were combined across datasets, retaining only WT samples, and gene and TE locus features with zero counts across all retained samples were removed. Counts per million (CPM) were calculated using edgeR v4.0.16 [63]. Gene features were then excluded, and the resulting TE CPM matrix was log-transformed [log_2_(CPM + 1)] and used for model construction.

Chronological age was modeled as a continuous outcome using elastic-net penalized linear regression implemented with the glmnet v4.1-10 [64] package in R, and model performance was evaluated using nested cross-validation. In the outer cross-validation procedure, samples were divided into three folds, with biological replicates randomly distributed across folds within each study and chronological age group. For each outer iteration, one fold was withheld for testing and the two remaining folds were used for model training. Within each outer training set, leave-one-out (inner) cross-validation was performed to optimize the elastic-net hyperparameters α and λ. Each inner fold contained one sample withheld for evaluating prediction error, while the remaining samples in the outer training set were used for model fitting. Candidate α values ranging from 0 to 1 in increments of 0.01 were evaluated, with λ optimized independently for each α by minimizing the cross-validation mean squared error (MSE). Following hyperparameter optimization, a model was fitted using all outer training samples with the selected α and λ and applied to the held-out outer test samples. Predictor variables were standardized internally during model fitting. This procedure was repeated until every sample had received an out-of-fold age prediction. Using the combined out-of-fold predictions, predictive performance was assessed through Pearson’s correlation coefficient, mean absolute error (MAE), and predictive coefficient of determination (R^2^).

Following cross-validation, the final TE aging clock was trained using all 42 samples. The elastic-net mixing parameter α was selected based on the lowest average inner cross-validation MSE across the three outer folds, resulting in α = 1 (LASSO regression). The regularization parameter λ was subsequently selected using five-fold cross-validation with samples randomly assigned to folds. The final model was fitted using the λ yielding the minimum cross-validation error (lambda.min), and 24 TE loci with nonzero regression coefficients were retained as the clock features. The fitted model was frozen and saved for subsequent application to independent RNA-sequencing datasets for external validation.

We leveraged additional independent, publicly available bulk RNA-sequencing datasets from aging WT *C. elegans* (GSE102537 [16], GSE190068 [17], GSE46051 [18]) to apply and test our finalized clock. Counts for all annotated gene and TE features in these validation datasets were normalized to CPM and transformed [log_2_(CPM + 1)]. Expression values for the TE loci included in the frozen clock were extracted and supplied to the model to generate chronological age predictions. Associations between TE-predicted age, chronological age, and either genotype or treatment were assessed using linear regression. For datasets spanning multiple chronological ages within a single genotype and absent a treatment, linear models (Predicted Age ∼ Chronological Age) were used to evaluate associations between predicted age and chronological age. For datasets spanning multiple chronological ages and either multiple genotypes or multiple treatment groups, interaction models (Predicted Age ∼ Chronological Age * Treatment or Predicted Age ∼ Chronological Age * Genotype) were used to determine whether the relationship between predicted and chronological age differed between genetic or experimental conditions. The chronological age term represented the association between predicted and chronological age in the control group. The genotype or treatment term represented differences in predicted age relative to the corresponding control at chronological age zero, while the interaction term represented differences in the age-associated slopes between experimental conditions.

## ACKNOWLEDGEMENTS

This work was funded by the Hevolution Foundation award HF AGE-004 to SPC and T32AG052374 to JIB. We thank WormBase for database curation and data access. Some illustrations used to assemble this manuscript’s figures were obtained from the NIAID NIH BIOART Source (bioart.niaid.nih.gov) or Bioicons (bioicons.com).

## Author contributions

Conceptualization: JIB and SPC; Data curation: JIB; Formal analysis: JIB; Visualization: JIB and SPC; Writing – original draft: JIB and SPC; Writing – review & editing: JIB and SPC; Supervision and Funding acquisition: SPC.

## Data and materials availability

The code utilized in this manuscript will be available after publication at https://github.com/juanb001/2026_C_elegans_Transposon_Transcriptional_Landscape. All other data are available in the main text or the supplementary materials.

## SUPPLEMENTARY MATERIALS

### Supplementary Tables

**Supplementary Table S1. Statistical analyses of aging whole-animal transcriptomes.** DESeq2 and limma association analyses of whole-organism TE transcriptional levels and chronological age in wild-type aging *C. elegans*.

**Supplementary Table S2. Statistical analyses of TE-associated network modules.** Limma association analyses and functional enrichment analyses of TE-associated network modules.

**Supplementary Table S3. Statistical analyses of RNA-seq data for perturbations in candidate TE regulators.** DESeq2 and limma association analyses of TE transcriptional levels and perturbations in candidate TE transcriptional regulators.

**Supplementary Table S4. Statistical analyses of snRNA-seq data.** Statistics for FindAllMarkers, DESeq2, and GSVA analyses of snRNA-seq data.

**Supplementary Table S5. TE clock sample and model parameter lists.** The TE clock model and underlying training and validation samples.

### Supplementary Figures

**Figure S1.**
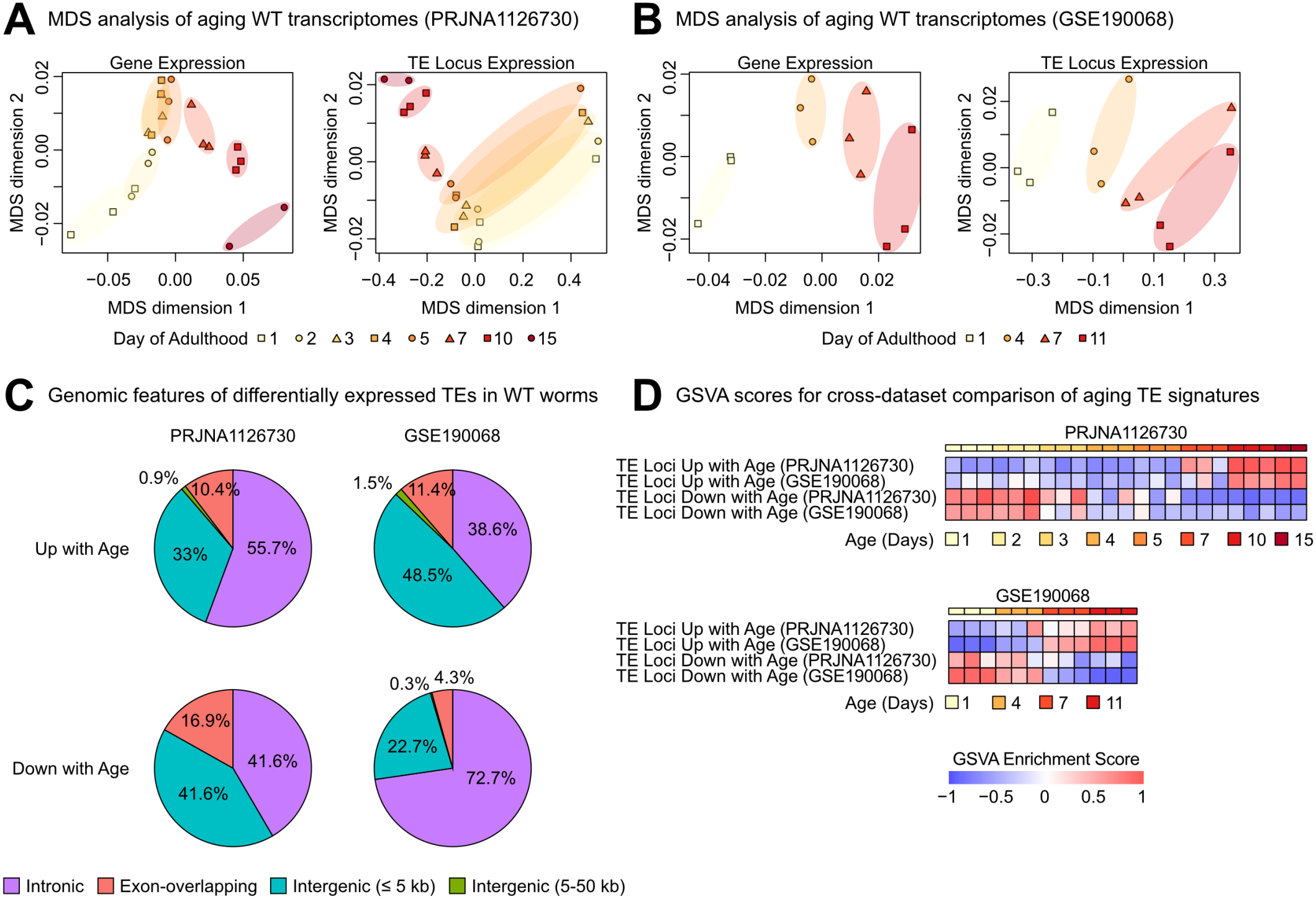
The TE transcriptome shifts globally with age. MDS analysis of the gene and transposable element transcriptomes for aging WT animals from studies **(A)** PRJNA1126730 and **(B)** GSE190068. **(C)** Pie charts quantifying the genomic sources (intronic, exonic, or intergenic) of TE loci significantly (FDR < 5%) differentially expressed with age in studies PRJNA1126730 and GSE190068. **(D)** Heatmaps cross-comparing age-associated changes in enrichment of the aging TE loci signatures identified from studies PRJNA1126730 and GSE190068. Colors correspond to unscaled, per-sample signature GSVA enrichment scores. Positive and negative GSVA scores indicate relative enrichment and depletion of a signature, respectively. GSVA scores for all signatures shown were significantly (FDR < 5%) associated with age. N = 2-3 biological replicates per aging group in study PRJNA1126730, and N = 3 biological replicates per aging group in study GSE190068. FDR: False Discovery Rate, MDS: Multidimensional scaling, GSVA: Gene Set Variation Analysis, TE: Transposable Element, WT: Wild-type.

**Figure S2.**
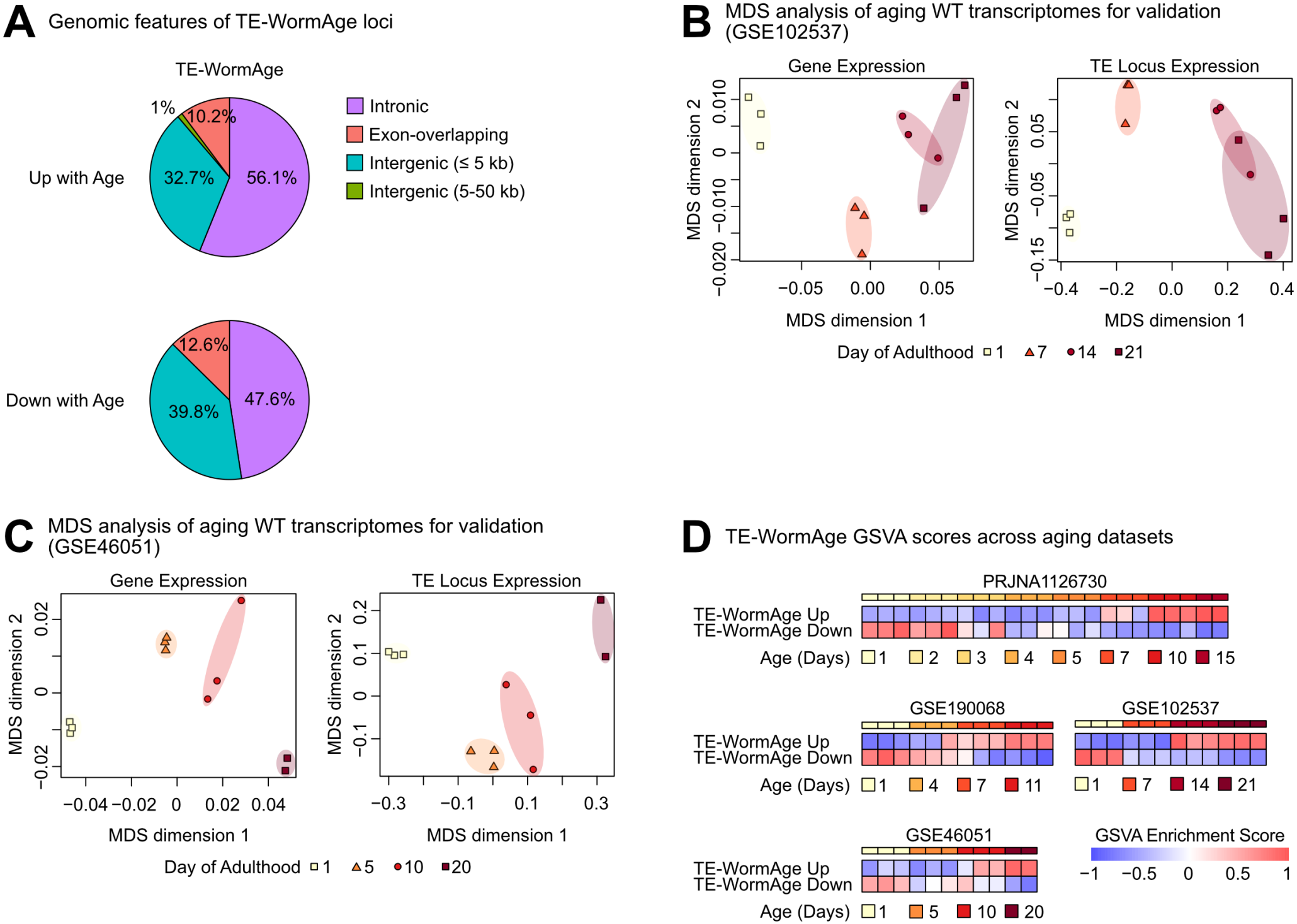
Independent datasets recapitulate the TE-WormAge signature. **(A)** Pie charts quantifying the genomic sources (intronic, exonic, or intergenic) of TE loci in the TE-WormAge signature. MDS analysis of the gene and transposable element transcriptomes for aging WT animals from studies **(B)** GSE102537 and **(C)** GSE46051 used for external validation of the TE-WormAge signature. **(D)** Heatmaps for age-associated changes in enrichment of the TE-WormAge signature across the studies used to develop (PRJNA1126730; GSE190068) and validate (GSE102537; GSE46051) the signature. Colors correspond to unscaled, per-sample signature GSVA enrichment scores. Positive and negative GSVA scores indicate relative enrichment and depletion of a signature, respectively. GSVA scores for all signatures shown were significantly (FDR < 5%) associated with age. N = 2-3 biological replicates per aging group in all studies. FDR: False Discovery Rate, MDS: Multidimensional scaling, GSVA: Gene Set Variation Analysis, TE: Transposable Element, WT: Wild-type.

**Figure S3.**
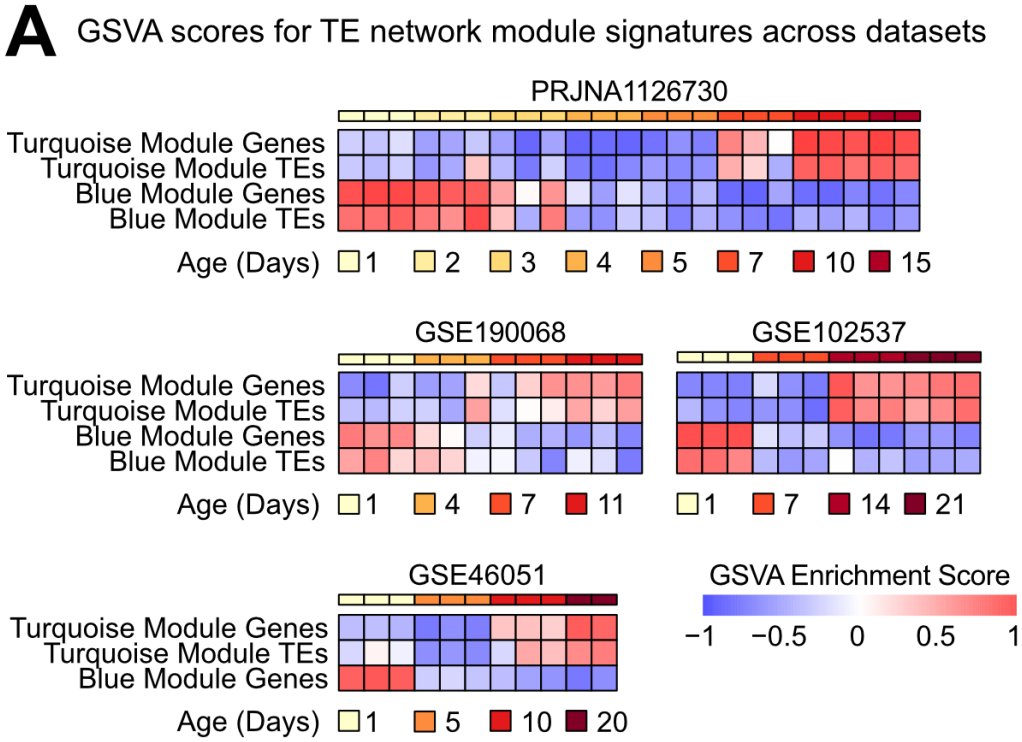
Independent datasets recapitulate aging-associated TE network module signatures. **(A)** Heatmaps for age-associated changes in enrichment of the TE network module signatures identified from study PRJNA1126730 and then externally tested for reproducibility in studies GSE190068, GSE102537, and GSE46051. Colors correspond to unscaled, per-sample signature GSVA enrichment scores. Positive and negative GSVA scores indicate relative enrichment and depletion of a signature, respectively. GSVA scores for all signatures shown were significantly (FDR < 5%) associated with age. N = 2-3 biological replicates per aging group in all studies. FDR: False Discovery Rate, GSVA: Gene Set Variation Analysis, TE: Transposable Element.

**Figure S4.**
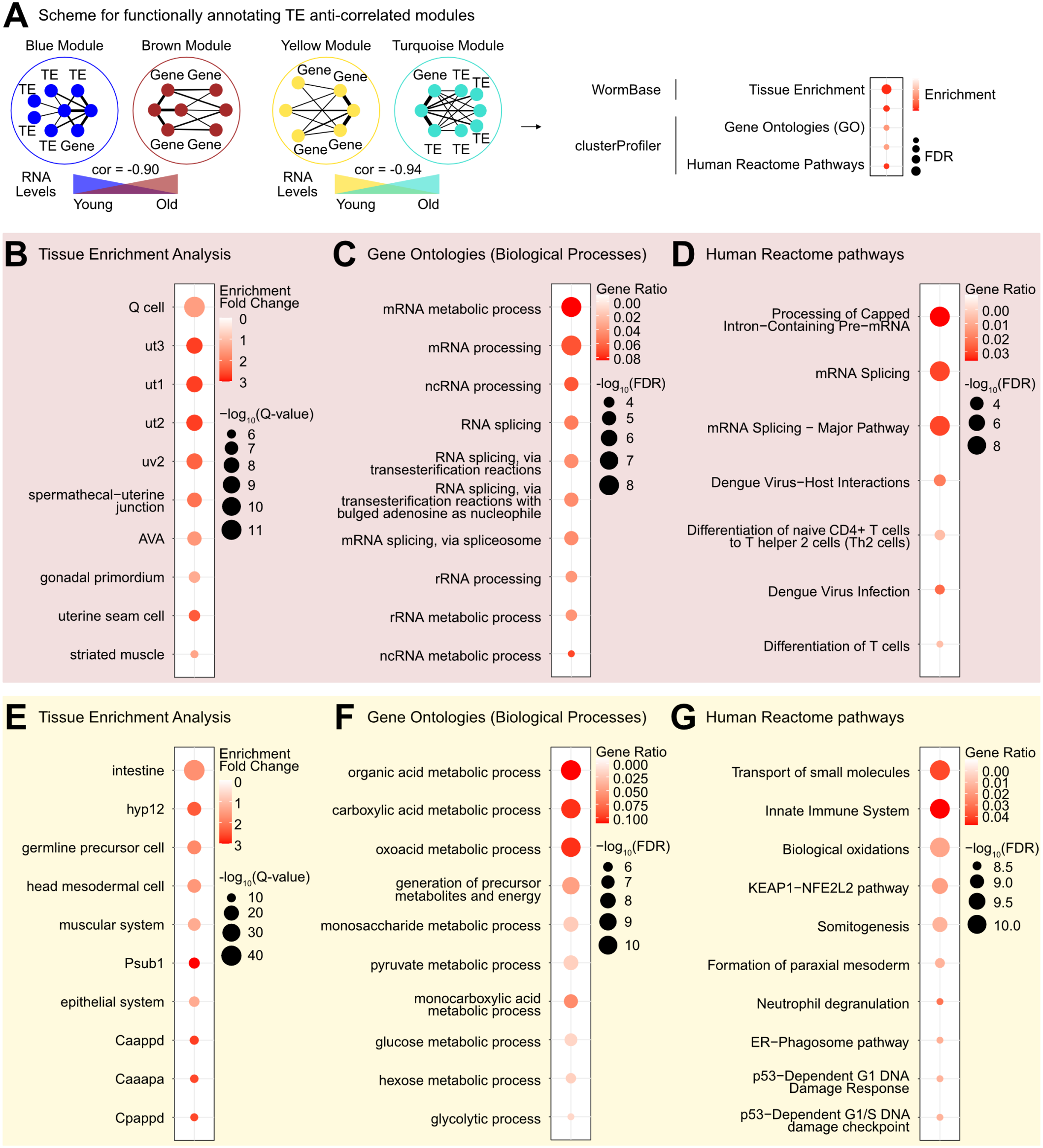
TE anti-correlated network modules are enriched for RNA processing and specific stress response pathways. **(A)** Scheme for conducting tissue and functional enrichment analyses of top TE anti-correlated modules. Dot plots highlighting significantly enriched **(B)** tissue signatures (q-value < 5%), **(C)** GO biological processes (FDR < 5%), and **(D)** human Reactome pathways in the brown co-expression network module. Also shown are dot plots highlighting significantly enriched **(E)** tissue signatures (q-value < 5%), **(F)** GO biological processes (FDR < 5%), and **(G)** human Reactome pathways in the yellow co-expression network module. FDR: False Discovery Rate, GO: Gene Ontology, TE: Transposable Element.

**Figure S5.**
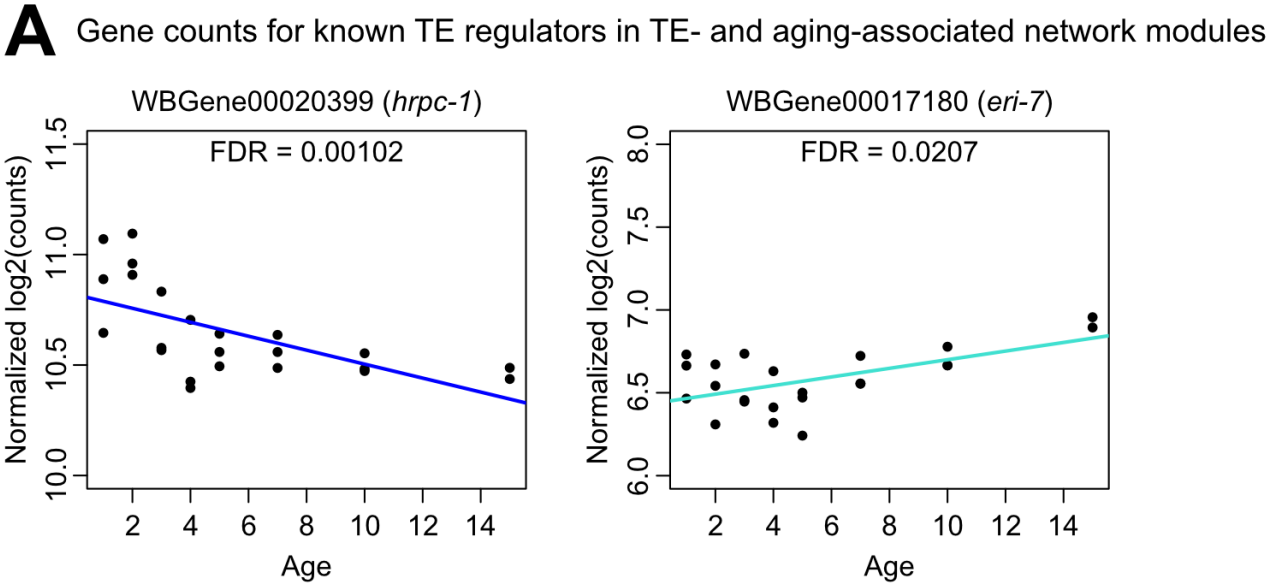
Known TE regulators are nodes in aging-associated TE network modules. **(A)** Scatterplots for *hrpc-1*, a blue module gene, and *eri-7*, a turquoise module gene, gene counts across age in study PRJNA1126730, from which the co-expression network was constructed. The statistical significance of the association between gene expression and age was assessed using DESeq2, and the corresponding FDRs are shown. For visualization purposes only, linear regressions of normalized log_2_(gene counts) versus age are also shown. N = 2-3 biological replicates per age group. FDR: False Discovery Rate, TE: Transposable Element.

**Figure S6.**
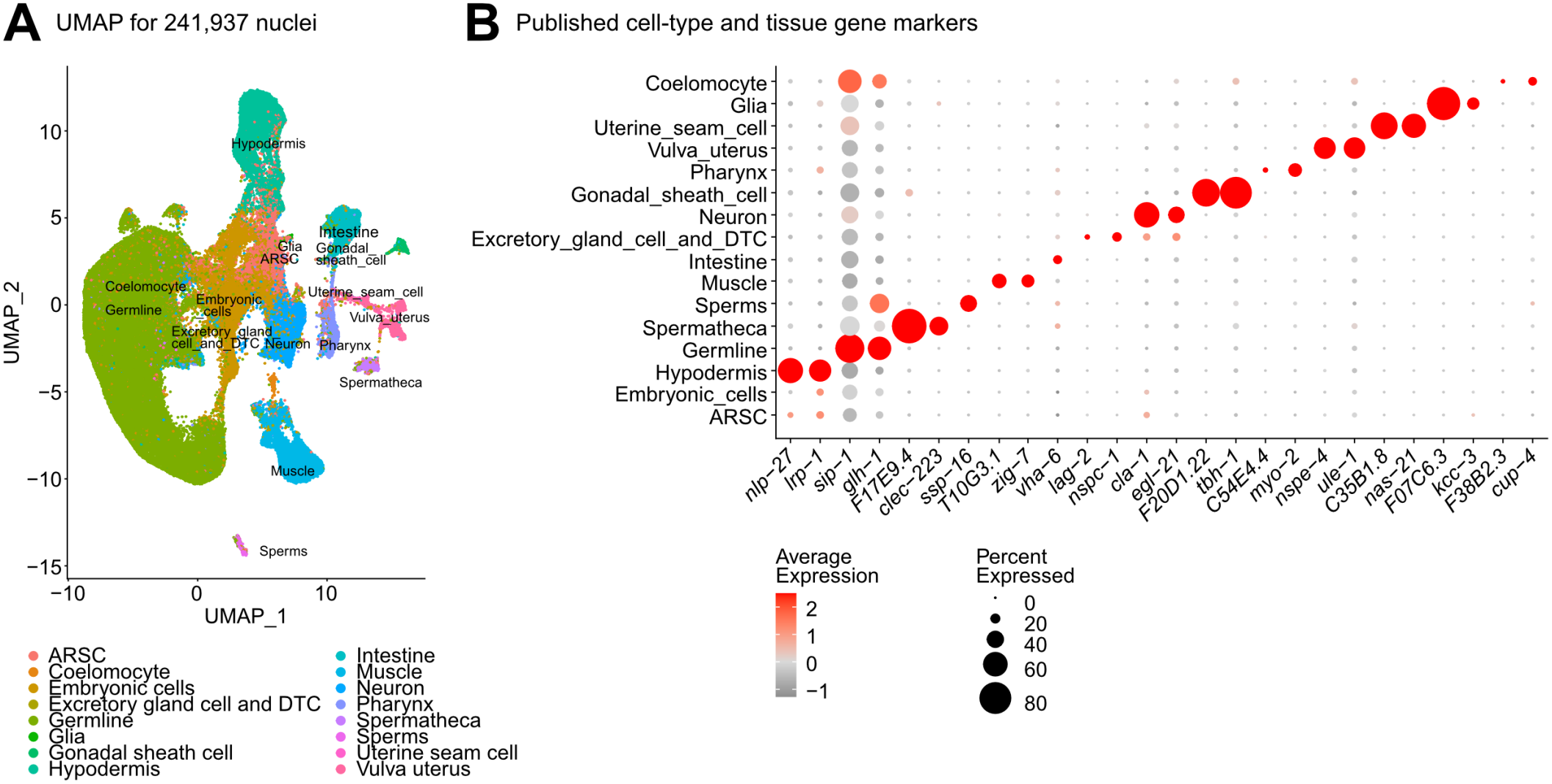
Quality control of snRNA-seq data. **(A)** A UMAP plot of the 241,937 nuclei analyzed from study GSE229022, using gene and TE locus counts and color-coding nuclei based on the cell-type or tissue-type designation used in the original publication from Gao et al. (2024). **(B)** A dot plot showing the relative expression levels and fractions of nuclei expressing marker genes previously identified in the original publication for each cell-type and tissue-type. All detectable markers are shown, irrespective of statistical significance in our reanalysis. The dot color represents the scaled average expression of a given marker in a given cell- or tissue-type. The dot size represents the percentage of cells expressing a marker. TE: Transposable Element, UMAP: Uniform Manifold Approximation and Projection.

**Figure S7.**
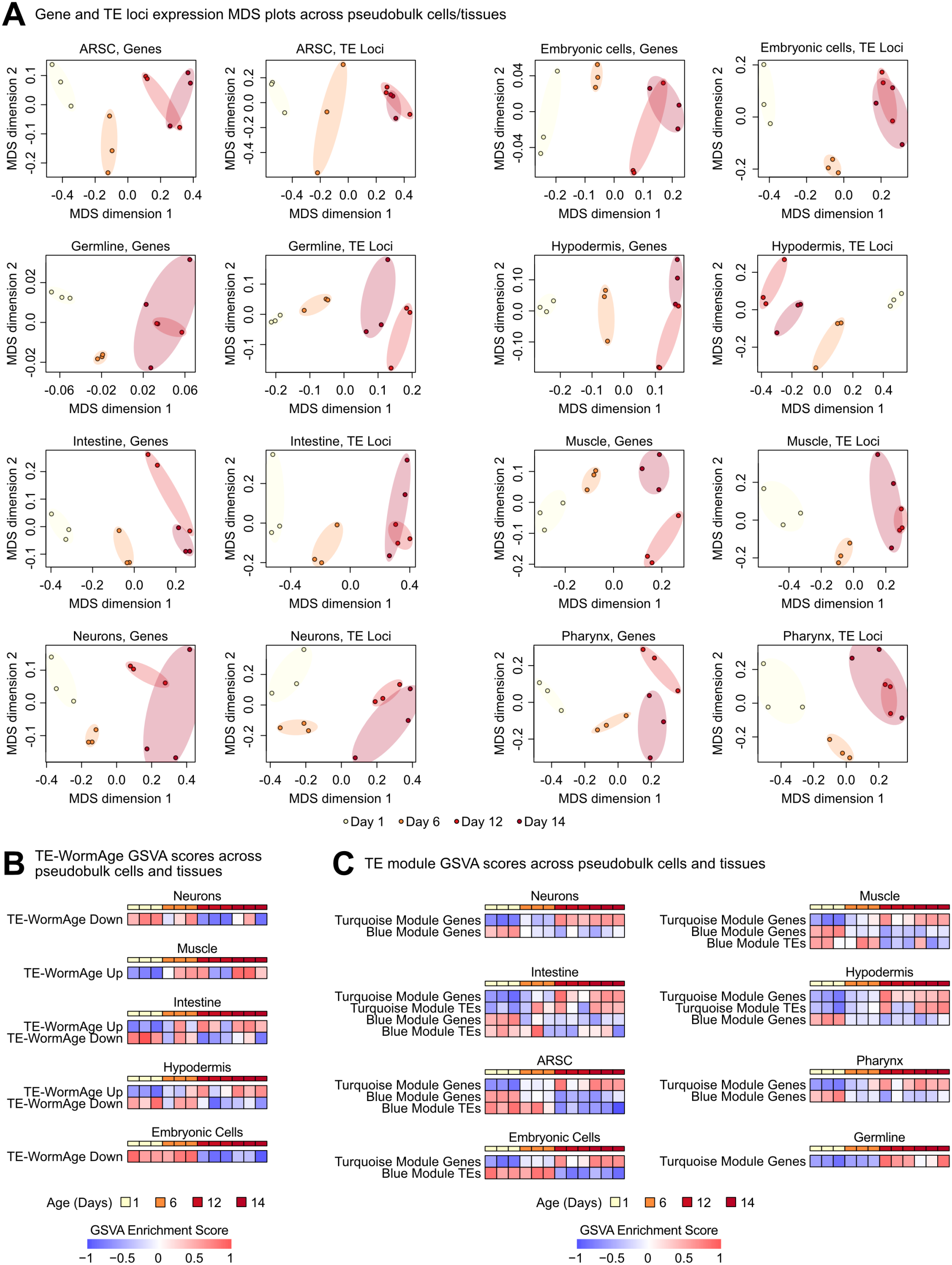
Pseudobulk cell and tissue TE transcriptomic profiles are remodeled during aging. **(A)** MDS analysis of the gene and transposable element transcriptomes for pseudobulk cell-types and tissues from WT animals. **(B)** Heatmaps for significant (FDR < 5%) age-associated changes in enrichment of the TE-WormAge signature across cell-types and tissues from WT animals. Colors correspond to unscaled, per-sample signature GSVA enrichment scores. Positive and negative GSVA scores indicate relative enrichment and depletion of a signature, respectively. N = 3 biological replicates per aging group. **(C)** Heatmaps for significant (FDR < 5%) age-associated changes in enrichment of TE module signatures across cell-types and tissues from WT animals. Colors correspond to unscaled, per-sample signature GSVA enrichment scores. Positive and negative GSVA scores indicate relative enrichment and depletion of a signature, respectively. N = 3 biological replicates per aging group. FDR: False Discovery Rate, GSVA: Gene Set Variation Analysis, MDS: Multidimensional scaling, TE: Transposable Element, WT: Wild-type.

## REFERENCES

1. Chang, C., et al., Transposon regulation in the Caenorhabditis elegans germline and soma. Genetics, 2026. 233(1).

2. Wood, J.G., et al., Chromatin-modifying genetic interventions suppress age-associated transposable element activation and extend life span in Drosophila. Proceedings of the National Academy of Sciences, 2016. 113(40): p. 11277–11282.

3. De Cecco, M., et al., L1 drives IFN in senescent cells and promotes age-associated inflammation. Nature, 2019. 566(7742): p. 73–78.

4. Lai, R.W., et al., Multi-level remodeling of transcriptional landscapes in aging and longevity. BMB Rep, 2019. 52(1): p. 86–108.

5. Sturm, Á., et al., Downregulation of transposable elements extends lifespan in Caenorhabditis elegans. Nature Communications, 2023. 14(1): p. 5278.

6. Bagijn, M.P., et al., Function, Targets, and Evolution of Caenorhabditis elegans piRNAs. Science, 2012. 337(6094): p. 574–578.

7. Lee, H.C., et al., C. elegans piRNAs mediate the genome-wide surveillance of germline transcripts. Cell, 2012. 150(1): p. 78–87.

8. Reed, K.J., et al., Widespread roles for piRNAs and WAGO-class siRNAs in shaping the germline transcriptome of Caenorhabditis elegans. Nucleic Acids Res, 2020. 48(4): p. 1811–1827.

9. Fischer, S.E.J. and G. Ruvkun, Caenorhabditis elegans ADAR editing and the ERI-6/7/MOV10 RNAi pathway silence endogenous viral elements and LTR retrotransposons. Proceedings of the National Academy of Sciences, 2020. 117(11): p. 5987–5996.

10. Gualandi, N., et al., Meta-Analysis Suggests That Intron Retention Can Affect Quantification of Transposable Elements from RNA-Seq Data. Biology (Basel), 2022. 11(6).

11. Jin, Y., et al., TEtranscripts: a package for including transposable elements in differential expression analysis of RNA-seq datasets. Bioinformatics, 2015. 31(22): p. 3593–3599.

12. Teissandier, A., et al., Tools and best practices for retrotransposon analysis using high-throughput sequencing data. Mobile DNA, 2019. 10(1): p. 52.

13. Pabis, K., et al., A concerted increase in readthrough and intron retention drives transposon expression during aging and senescence. Elife, 2024. 12.

14. Meyer, D.H. and B. Schumacher, BiT age: A transcriptome-based aging clock near the theoretical limit of accuracy. Aging Cell, 2021. 20(3): p. e13320.

15. Ansaloni, F., et al., Exploratory analysis of transposable elements expression in the C. elegans early embryo. BMC Bioinformatics, 2019. 20(Suppl 9): p. 484.

16. Debès, C., et al., Ageing-associated changes in transcriptional elongation influence longevity. Nature, 2023. 616(7958): p. 814–821.

17. Ham, S., et al., Systematic transcriptome analysis associated with physiological and chronological aging in Caenorhabditis elegans. Genome Res, 2022. 32(11-12): p. 2003–2014.

18. Schmeisser, S., et al., Neuronal ROS signaling rather than AMPK/sirtuin-mediated energy sensing links dietary restriction to lifespan extension. Molecular Metabolism, 2013. 2(2): p. 92–102.

19. LaRocca, T.J., A.N. Cavalier, and D. Wahl, Repetitive elements as a transcriptomic marker of aging: Evidence in multiple datasets and models. Aging Cell, 2020. 19(7): p. e13167.

20. Schiksnis, Erin C., Ian A. Nicastro, and Amy E. Pasquinelli, Full-length direct RNA sequencing reveals extensive remodeling of RNA expression, processing and modification in aging Caenorhabditis elegans. Nucleic Acids Research, 2024. 52(22): p. 13896–13913.

21. Consortium*, T.C.e.S., Genome Sequence of the Nematode C. elegans: A Platform for Investigating Biology. Science, 1998. 282(5396): p. 2012–2018.

22. Stein, L.D., et al., The Genome Sequence of Caenorhabditis briggsae: A Platform for Comparative Genomics. PLOS Biology, 2003. 1(2): p. e45.

23. Hänzelmann, S., R. Castelo, and J. Guinney, GSVA: gene set variation analysis for microarray and RNA-Seq data. BMC Bioinformatics, 2013. 14(1): p. 7.

24. Ritchie, M.E., et al., *limma powers differential expression analyses for RNA-sequencing and microarray studies*. Nucleic Acids Research, 2015. 43(7): p. e47–e47.

25. Saul, D., et al., A new gene set identifies senescent cells and predicts senescence-associated pathways across tissues. Nature Communications, 2022. 13(1): p. 4827.

26. Avelar, R.A., et al., A multidimensional systems biology analysis of cellular senescence in aging and disease. Genome Biology, 2020. 21(1): p. 91.

27. Tacutu, R., et al., Human Ageing Genomic Resources: new and updated databases. Nucleic Acids Research, 2018. 46(D1): p. D1083–D1090.

28. Langfelder, P. and S. Horvath, WGCNA: an R package for weighted correlation network analysis. BMC Bioinformatics, 2008. 9(1): p. 559.

29. Thériault, V., et al., Impact of bacterial inactivation methods on Caenorhabditis elegans feeding and healthspan. Scientific Reports, 2025. 15(1): p. 43686.

30. Sohn, J., et al., Phenylalanyl-tRNA synthetase FARS-1/FARSA balances longevity and immunity by downregulating endogenous mitochondrial double-stranded RNAs. Molecular Cell, 2026. 86(12): p. 2373–2389.e13.

31. Guo, Y., C. Tocchini, and R. Ciosk, CLK-2/TEL2 is a conserved component of the nonsense-mediated mRNA decay pathway. PLoS One, 2021. 16(1): p. e0244505.

32. Gao, S.M., et al., Aging atlas reveals cell-type-specific effects of pro-longevity strategies. Nature Aging, 2024. 4(7): p. 998–1013.

33. Zheng, G.X.Y., et al., Massively parallel digital transcriptional profiling of single cells. Nature Communications, 2017. 8(1): p. 14049.

34. Rodríguez-Quiroz, R. and B. Valdebenito-Maturana, SoloTE for improved analysis of transposable elements in single-cell RNA-Seq data using locus-specific expression. Communications Biology, 2022. 5(1): p. 1063.

35. Hao, Y., et al., Dictionary learning for integrative, multimodal and scalable single-cell analysis. Nature Biotechnology, 2024. 42(2): p. 293–304.

36. Chung, N., et al., Transcriptome analyses of tumor-adjacent somatic tissues reveal genes co-expressed with transposable elements. Mobile DNA, 2019. 10(1): p. 39.

37. Love, M.I., W. Huber, and S. Anders, Moderated estimation of fold change and dispersion for RNA-seq data with DESeq2. Genome Biology, 2014. 15(12): p. 550.

38. Zarse, K., et al., Impaired Insulin/IGF1 Signaling Extends Life Span by Promoting Mitochondrial L-Proline Catabolism to Induce a Transient ROS Signal. Cell Metabolism, 2012. 15(4): p. 451–465.

39. Rollins, J.A., et al., Dietary restriction induces posttranscriptional regulation of longevity genes. Life Science Alliance, 2019. 2(4): p. e201800281.

40. Wang, X., et al., Ageing induces tissue-specific transcriptomic changes in Caenorhabditis elegans. The EMBO Journal, 2022. 41(8): p. EMBJ2021109633.

41. Li, C.L., et al., Region-specific H3K9me3 gain in aged somatic tissues in Caenorhabditis elegans. PLoS Genet, 2021. 17(9): p. e1009432.

42. Schreiner, W.P., et al., Remodeling of the Caenorhabditis elegans non-coding RNA transcriptome by heat shock. Nucleic Acids Res, 2019. 47(18): p. 9829–9841.

43. Zhao, H.Q., et al., Profiling the RNA editomes of wild-type C. elegans and ADAR mutants. Genome Res, 2015. 25(1): p. 66–75.

44. Bravo, J.I., et al., A multi-omics analysis of human fibroblasts overexpressing an Alu transposon reveals widespread disruptions in aging-associated pathways. Geroscience, 2025.

45. Bravo, J.I., et al., Acute LINE-1 overexpression rewires the transcriptome, proteome and secretome of primary human fibroblasts. bioRxiv, 2026.

46. Zhao, K., et al., LINE1 contributes to autoimmunity through both RIG-I- and MDA5-mediated RNA sensing pathways. Journal of Autoimmunity, 2018. 90: p. 105–115.

47. Luqman-Fatah, A., et al., The interferon stimulated gene-encoded protein HELZ2 inhibits human LINE-1 retrotransposition and LINE-1 RNA-mediated type I interferon induction. Nature Communications, 2023. 14(1): p. 203.

48. Lindholm, H.T., R. Chen, and D.D. De Carvalho, Endogenous retroelements as alarms for disruptions to cellular homeostasis. Trends in Cancer, 2023. 9(1): p. 55–68.

49. Lee, S., et al., LocusMasterTE: integrating long-read RNA sequencing improves locus-specific quantification of transposable element expression. Genome Biol, 2025. 26(1): p. 72.

50. Chen, S., et al., *fastp: an ultra-fast all-in-one FASTQ preprocessor*. Bioinformatics, 2018. 34(17): p. i884–i890.

51. Dyer, S.C., et al., Ensembl 2025. Nucleic Acids Research, 2025. 53(D1): p. D948–D957.

52. Dobin, A., et al., STAR: ultrafast universal RNA-seq aligner. Bioinformatics, 2012. 29(1): p. 15–21.

53. Cinar, O. and W. Viechtbauer, The poolr Package for Combining Independent and Dependent p Values. Journal of Statistical Software, 2022. 101(1): p. 1–42.

54. Quinlan, A.R. and I.M. Hall, BEDTools: a flexible suite of utilities for comparing genomic features. Bioinformatics, 2010. 26(6): p. 841–2.

55. Angeles-Albores, D., et al., Two new functions in the WormBase Enrichment Suite. MicroPubl Biol, 2018. 2018.

56. Wu, T., et al., clusterProfiler 4.0: A universal enrichment tool for interpreting omics data. The Innovation, 2021. 2(3): p. 100141.

57. Milacic, M., et al., The Reactome Pathway Knowledgebase 2024. Nucleic Acids Research, 2023. 52(D1): p. D672–D678.

58. Kaminow, B., D. Yunusov, and A. Dobin, STARsolo: accurate, fast and versatile mapping/quantification of single-cell and single-nucleus RNA-seq data. bioRxiv, 2021: p. 2021.05.05.442755.

59. Bao, W., K.K. Kojima, and O. Kohany, Repbase Update, a database of repetitive elements in eukaryotic genomes. Mob DNA, 2015. 6: p. 11.

60. Kent, W.J., et al., The human genome browser at UCSC. Genome Res, 2002. 12(6): p. 996–1006.

61. Crowell, H.L., et al., *muscat detects subpopulation-specific state transitions from multi-sample multi-condition single-cell transcriptomics data*. Nature Communications, 2020. 11(1): p. 6077.

62. Danecek, P., et al., Twelve years of SAMtools and BCFtools. Gigascience, 2021. 10(2).

63. Robinson, M.D., D.J. McCarthy, and G.K. Smyth, edgeR: a Bioconductor package for differential expression analysis of digital gene expression data. Bioinformatics, 2010. 26(1): p. 139–40.

64. Friedman, J.H., T. Hastie, and R. Tibshirani, Regularization Paths for Generalized Linear Models via Coordinate Descent. Journal of Statistical Software, 2010. 33(1): p. 1–22.

